# DNA damage induces transient chromatin remodeling at primate endogenous retroviral elements in human cardiomyocytes

**DOI:** 10.64898/2026.12.09.772716

**Authors:** E. Renee Matthews, Raodatullah O. Abodunrin, Emma. M. Pfortmiller, Omar D. Johnson, John D. Hurley, Steven Yu, José A. Gutiérrez, Alyssa R. Bogar, Michelle C. Ward

**Affiliations:** Department of Biochemistry and Molecular Biology, University of Texas Medical Branch, Galveston, Texas, 77555, USA; Pharmacology and Toxicology Graduate Program, University of Texas Medical Branch, Galveston, Texas, 77555, USA; Biochemistry, Cellular and Molecular Biology Graduate Program, University of Texas Medical Branch, Galveston, Texas, 77555, USA; MD-PhD Combined Degree Program, University of Texas Medical Branch, Galveston, Texas, 77555, USA

**Keywords:** endogenous retrovirus, chromatin, DNA damage, gene regulation

## Abstract

Human endogenous retroviruses (ERVs) are predominantly maintained in repressive chromatin states; however whether they undergo dynamic chromatin remodeling in response to cellular stress in healthy cells, and whether these changes persist following stress removal, remains unknown. Here, we investigated ERV chromatin dynamics in cardiomyocytes following doxorubicin-induced DNA damage by profiling H3K27ac enrichment after 24 hours of treatment and 24 and 144 hours of recovery. We identified 6,623 transiently-responsive regions and 1,385 sustainably-responsive regions. Transiently-responsive regions are enriched for several ERV1 families, including the primate-specific MER61E and LTR10E families, and associate with increased chromatin accessibility following DNA damage. Transiently-responsive ERV1 instances are enriched for p53 binding motifs. To further characterize chromatin dynamics, we profiled H3K36me3, H3K27me3 and H3K9me3 to infer chromatin state transitions. Both ERV1 families are predominantly associated with repressive chromatin states across conditions and timepoints; however transiently-responsive elements show shifts to enhancer states following DNA damage that return to repressive states during recovery. Together, our study identifies a subset of p53 binding site-containing primate-specific ERVs that undergo transient chromatin remodeling during DNA damage, which highlights the dynamic regulation of ERV chromatin in response to cellular stress.

## Introduction

Transposable elements (TEs) make up approximately 46% of the human genome (1). Given that TEs can be a threat to genome integrity, they are often silenced through epigenetic modifications including DNA methylation and H3K9me3, a marker of constitutive heterochromatin (2). However, they can also contain transcription factor binding sites and act as gene regulatory elements. Indeed, as many as 25% of human candidate *cis*-regulatory elements are derived from TEs (3).

Endogenous retroviruses (ERVs) are a family of TEs within the long terminal repeat (LTR) class that arose from proviruses that integrated into host genomes and now comprise ∼9% of the human genome (4). Amongst TEs, ERVs have a disproportionate contribution to cell type-specific open chromatin regions, particularly in those that are primate-specific, suggesting gene regulatory effects relevant to species-specific phenotypes (5).

Because of the potential deleterious effects of ERVs on genome integrity and function, these elements are repressed through epigenetic modifications to the DNA sequence and histone proteins (6). They are targeted by sequence-specific KRAB-containing zinc finger genes that recruit repressive machinery including KAP1 and SETDB1 to establish the H3K9me3 repressive histone modification (7). Loss of epigenetic repression leads to aberrant expression of ERVs in disease states including inflammation, neurodegeneration and cancer (8–10).

Chromatin states, defined by the presence of specific combinations of histone modifications, indicate gene regulatory activity or inactivity, and are dynamic and context dependent (11,12). Chromatin can therefore be remodeled in response to endogenous and exogenous stimuli including those that induce DNA damage (13). DNA damage is a physiologically-relevant cellular stress that alters chromatin, and induces a well-established gene regulatory cascade mediated by activation of p53 and other DNA damage response elements leading to the initiation of transcriptional programs (14,15). The DNA damage response associates with the acquisition of H3K27ac, a histone modification associated with active gene regulatory regions at enhancers and promoters (16). We have previously shown that DNA damage induces changes to chromatin accessibility at thousands of regions across the genome in healthy cardiomyocytes, and induces thousands of gene expression changes (17,18). Hundreds of these gene expression changes persist following removal of the DNA-damaging agent (19).

ERVs can harbor latent regulatory potential by acquiring active histone modifications in the absence of host repressive machinery (20). Similarly, ERVs can become active regulatory elements in the presence of immune, oncogenic or environmental stimuli (21–23). The extent to which DNA damage remodels the chromatin landscape at ERV-derived sequences and whether these changes are transient or persist is unclear.

We therefore designed a study to investigate whether the chromatin landscape of human ERV elements is affected by DNA damage. Chromatin responses in mitotic cells are confounded by the processes of cell division and DNA replication. We therefore chose to use cardiomyocytes derived from induced pluripotent stem cells (iPSC-CMs) as healthy post-mitotic cells. We profiled the distribution of two active (H3K27ac and H3K36me3) and two repressive histone modifications (H3K9me3 and H3K27me3) in iPSC-CMs from five individuals following 24 hours of treatment with the DNA damage-inducing agent doxorubicin (DOX) and a vehicle control, and following 24 and 144 hours of recovery from treatment. We found that specific ERV subtypes transiently acquire active chromatin features in response to DNA damage that dissipate following recovery from treatment.

## Methods

### Induced pluripotent stem cell lines

iPSCs were sourced from the iPSC Collection for Omic Research (iPSCORE) Resource, generated by Dr. Kelly A. Frazer at the University of California San Diego as part of the National Heart, Lung, and Blood Institute Next-Gen Consortium (24). All lines are reprogrammed from skin fibroblasts. Cell lines may be obtained through contacting Dr. Kelly A. Frazer at the University of California San Diego or through the biorepository at the WiCell Research Institute (Madison, WI, USA).

Five human iPSC lines derived from two females and three males between the ages of 18 and 30 years were used in this study. These individuals are unrelated and have no prior history of disease. Details: Individual 1: UCSD132i-78-1, Female, age 21, Asian (Chinese); Individual 2: UCSD129i-75-1, Female, age 30, Asian (Irani); Individual 3: UCSD178i-17-3, Male, age 18, Asian (Japanese); Individual 4: UCSD154i-90-1, Male, age 23, Asian (Chinese); Individual 5: UCSD138i-84-1, Male, age 21, Asian (Chinese).

### iPSC maintenance

iPSCs were cultured in feeder-free conditions at 37 °C with 5% CO_2_ and atmospheric oxygen. iPSCs were maintained with mTESR1 (85850, Stem Cell Technology, Vancouver, BC, Canada) media with 1% Penicillin/Streptomycin (30-002-Cl, Corning, Bedford, MA, USA) on Matrigel Matrix (354277, Corning, Bedford, MA, USA) at a 1:100 dilution. iPSCs were passaged every 3-5 days as they reached a confluency of 60-80%.

### Cardiomyocyte differentiation

iPSCs were differentiated into cardiomyocytes as previously described (18,19). Briefly, iPSCs were seeded onto a Matrigel-coated 10 cm cell culture dish and maintained until reaching 85-90% confluency. On Day 0, Cardiomyocyte Differentiation Media (CDM) containing 500 mL RPMI 1640 (15-040-CM, Corning, Bedford, MA, USA), 10 mL B-27 minus insulin (A1895601, ThermoFisher Scientific, Waltham, MA, USA), 5 mL of GlutaMAX (35050-061, ThermoFisher Scientific) and 5 mL of Penicillin/Streptomycin (100X) (30-002-CI, Corning) containing the GSK3 inhibitor CHIR99021 trihydrochloride (4953, Tocris Bioscience, Bristol, UK) at a concentration of 12 μM and Matrigel at a 1:100 dilution, was added to the cells. Twenty-four hours later (Day 1), the media was replaced with fresh CDM without CHIR99021 or Matrigel. After an additional 48 hours (Day 3), 2 μM of the Wnt inhibitor Wnt-C59 (5148, Tocris Bioscience) was added to cells in CDM. CDM was replaced on Days 5, 7, 10, and 12 and spontaneous contractions of cells began between Day 7-10. iPSC-CMs were selected using Purification Media (PM) (500 mL RPMI without glucose (11879, ThermoFisher Scientific), 106.5 mg L-ascorbic acid 2-phosphate sesquimagnesium salt (sc228390, Santa Cruz Biotechnology, Santa Cruz, CA, USA), 3.33 mL 75 mg/mL Human Recombinant Albumin (A0237, Sigma-Aldrich, St Louis, MO, USA), 2.5 mL 1 M lactate in 1 M HEPES (L (+) lactic acid sodium (L7022, Sigma-Aldrich), and 5 mL Penicillin/Streptomycin (100X) (30-002-CI, Corning). PM was replaced on Days 14, 16, and 18. Purified iPSC-CMs were dissociated on Day 20 from the culture plate with 0.05% trypsin/0.53 mM EDTA (MT25052CI, Corning) and counted using a Countess 2 cell counter. iPSC-CMs were plated in Cardiomyocyte Maintenance Media (CMM) (500 mL DMEM without glucose (A14430-01, ThermoFisher Scientific), 50 mL FBS (MT35015CV, Corning), 990 mg galactose (G5388, Sigma-Aldrich), 5 mL 100 mM sodium pyruvate (11360-070, ThermoFisher Scientific), 2.5 mL 1 M HEPES (H3375, Sigma Aldrich), 5 mL 100X GlutaMAX (35050-061, ThermoFisher Scientific), and 5 mL Penicillin/Streptomycin (100X)(30-002-CI, Corning) to metabolically mature iPSC-CMs. 1.5 × 10^6^ cells were plated per well of a six-well plate. CMM was replaced on Days 23, 25, 27, 29.

### Drug stock preparation

Doxorubicin hydrochloride (D1515; Sigma-Aldrich) was dissolved in DMSO to create a 10 mM stock solution. Aliquots of 100 μL of the stock solution were prepared and stored at −80 °C. A working stock of the desired concentration was prepared in CMM immediately preceding treatment. All DMSO vehicle (VEH) control treatments were prepared using identical volumes to the DOX working stock.

### iPSC-CM treatment and collection

Day 29-30 iPSC-CMs from five individuals were treated with 0.5 μM DOX and matched VEH in CMM across three six-well plates. Following 24 h of treatment, one plate of DOX and VEH was harvested (tx+0). CMM was replaced on the remaining plates. Following 24 hours of recovery, one plate of DOX and VEH was harvested (tx+24). CMM was replaced 48 and 96 h after treatment (Day 32 +/-1, Day 34 +/-1). Following 144 h of recovery, the final DOX- and VEH-treated plate was collected (tx+144). At each timepoint, iPSC-CMs were washed with DPBS without calcium and magnesium. Ice-cold Stem-Pro Accutase (A1110501, ThermoFisher Scientific) was added and cells were incubated at 37 °C. After 10 min, cells were mechanically dislodged by gently pipetting with a 1 mL micropipette then returned to 37 °C for an additional 15 min. Cells were visually assessed under an EVOS microscope for dissociation and incubated in five min intervals until single cells were obtained or up to a 45 min maximum total time. Accutase was deactivated by adding an equal volume of CMM. Cells from each condition were divided into nine aliquots of ∼175,000 cells. Cell suspensions were centrifuged at 1,000 rpm for 5 min. Cell pellets were resuspended with 1 ml cryopreservation media (40 % CMM, 50 % FBS, 10 % DMSO) and stored in 500 µL aliquots at −80 °C until CUT&Tag library preparation.

### CUT&Tag library preparation

CUT&Tag libraries were generated for 30 samples for each histone modification (five individuals, two treatments and three timepoints). Batches were designed to include all treatments from each individual. Benchtop CUT&Tag was adapted from the previously described protocol (25) and Kaya-Okur & Henikoff protocols.io (https://dx.doi.org/10.17504/protocols.io.bcuhiwt6).

Cryopreserved iPSC-CMs were fast-thawed and centrifuged at 4 °C for 4 min at 1,000 g to remove cryopreservation media. Pellets were resuspended and washed twice in 1 mL of Wash Buffer [20 mM HEPES-KOH pH 7.5, 150 mM NaCl, 0.5 mM Spermidine, 1x Protease inhibitor cocktail; 11873580001, Roche)]. Nuclei were extracted on ice in 200 µL cold Nuclei Extraction buffer [NE Buffer; 20 mM HEPES-KOH pH 7.9, 10 mM KCl, 0.1% Triton X-100, 20% Glycerol, 0.5 mM Spermidine, 1x Protease Inhibitor cocktail] for 10 min. Nuclei were pelleted by centrifugation at 4 °C for 4 min at 1,300 g. Nuclei were resuspended in PBS and fixed with 0.1% formaldehyde solution for 2 min at room temperature. To terminate cross-linking, glycine was added to a final concentration of 0.1 M. After fixation, nuclei were centrifuged at 4 °C for 4 min at 1,300 g and resuspended in 1.5 mL of Wash Buffer. Concanavalin A-coated magnetic beads (BP531, Bangs Laboratories Inc, Fishers, IN, USA) were prepared as previously described (26). Fixed nuclei resuspended in 1.5 mL Wash Buffer were incubated with 10 µL of activated beads for 15 min at room temperature on an end-over-end rotator. Bead-associated nuclei were collected via magnet and unbound supernatant was discarded. The sample was resuspended in 50 µL of ice-cold Antibody Buffer [Wash Buffer with 2 mM EDTA and 0.1% BSA] with either a 1:50 dilution of the H3K27ac antibody (39034, Lot # 24117227-11, Active Motif, Carlsbad CA, USA), a 1:50 dilution of the Anti-Histone H3 (tri methyl K9) antibody (ab8898, Lot # 1063771-1, Abcam), a 1:50 dilution Tri-Methyl-Histone H3 (Lys27) Rabbit mAb C36B11 (9733S, Lot # 19,Cell Signaling Technology, Danvers, MA, USA) or a 1:50 dilution Histone H3K36me3 antibody pAb (61902, Lot # 23065105-12, ActiveMotif). Samples were incubated at 4 °C overnight on a tilt table. Excess primary antibody was removed using magnetic pelleting of bead-associated nuclei. Nuclei were resuspended in 100 µL of Guinea Pig anti-Rabbit IgG (Heavy & Light Chain) preabsorbed secondary antibody (ABIN101961; Lot # NE-200-032309, Antibodies-Online, Limerick, PA, USA) diluted 1:100 in Wash Buffer. The samples were incubated for 1 h at room temperature on a tilt table. The secondary antibody was removed using a magnetic stand to clear the supernatant. The bound samples were washed twice for 5 min with 1 mL of Wash Buffer.

Tagmentation began by incubating nuclei with 50 µL of a solution containing pAG-Tn5 (15-1017; Lot 23243004-C1, Epicypher, Durham, NC, USA) diluted 1:20 in ‘300 Buffer’ [20 mM HEPES, pH 7.5, 300 mM NaCl, 0.5 mM Spermidine, 1x Protease inhibitor cocktail] on a tilt table for 1 h at room temperature to bind with pAG-Tn5. Samples were pelleted using a magnetic stand and washed twice with 1 mL of ‘300 Buffer’. Samples were resuspended in 300 µL Tagmentation Buffer [10 mM MgCl_2_ in 300 Buffer] to activate tagmentation and incubated in a water bath at 37 °C for 1 h. To stop tagmentation, 0.5 M EDTA, 10% SDS, and 20 mg/mL Proteinase K was added sequentially to the sample for a final concentration of 0.01 M EDTA, 0.1% SDS, and 0.15 mg/mL Proteinase K. Samples were vortexed and incubated in a water bath at 55 °C for 1 h. DNA was extracted from the aqueous layer following PCI-Chloroform separation. The samples were chilled on ice and centrifuged at 4 °C for 10 min at 16,000 g. DNA was resuspended in 100% ethanol and centrifuged at 4 °C for 1 min at 16,000 g. DNA pellets were retained and air dried before being dissolved in 30 µL TE buffer [1 mM Tris-HCl pH 8, 0.1 mM EDTA].

Libraries were generated by combining 21 µL of DNA from each sample with 2 µL of a 10 µM uniquely barcoded i5 primer and 2 µL of a uniquely barcoded i7 prime (27). Each sample contained a unique barcode combination. A volume of 25 µL NEBNext HiFi 2 x PCR Master Mix (M0541S, New England Biolabs, Ipswich, MA, USA) was added and mixed. The sample was placed in a thermocycler with a heated lid using the following cycling conditions: 72 °C for 5 min; 98 °C for 30 s; 14 cycles of 98 °C for 10 s and 63 °C for 10 s; final extension at 72 °C for 1 min and hold at 8 °C. Post-PCR clean-up was performed by incubating libraries with 1.3 x volume of AMPureXP beads (A63881, Beckman Coulter, Brea, CA, USA) for 10 min at room temperature. Libraries were washed twice in 80% ethanol and eluted in 25 µL 10 mM Tris pH 8.0. To eliminate very large and small DNA fragments, libraries were processed through a double-sided cleanup by adding 0.55 x the volume of AMPureXP beads followed by 1.8 x the volume of beads.

Libraries were assessed for concentration and size distributions using Agilent Bioanalyzer High Sensitivity DNA Analysis. The samples for H3K27me3_Ind1_DOX_tx+144, H3K36me3_Ind3_VEH_tx+0, H3K36me3_Ind1_DOX_tx+0, and H3K9me3_Ind1_DOX_tx+24 failed to produce adequate libraries for sequencing and were not included in the sequencing pool. Libraries (n = 116) were quantified by qPCR before pooling. Libraries corresponding to the same histone modification were pooled and sequenced on separate lanes of an Element Biosciences AVITI 500 sequencer using 75-bp paired-end reads. In order to obtain sufficient read depth across samples, two additional library pools, each containing libraries representing multiple histone modifications, were sequenced on separate lanes. FASTQ files corresponding to the same biological sample were concatenated prior to downstream processing and analysis.

### CUT&Tag Sequencing Analysis

#### Sequencing read processing and alignment

Paired-end sequencing reads were quality checked using FastQC (https://www.bioinformatics.babraham.ac.uk/projects/fastqc/) and visualized with MultiQC (28). Cutadapt (29) was run to remove any adapter sequences using the universal adapter sequences of CTGTCTCTTATACACATCT and CTGTCTTATACACATCT. Reads were aligned to the hg38 genome using bowtie2 (30) with the following settings: -q --threads 16 --very-sensitive-local --no-mixed --no-discordant --phred33 -I 10 -X 700. Any reads mapping to mitochondria, blacklist regions (31), or more than one genome location were removed with samtools (32).

#### TSS enrichment

Genomic coordinates for human genes were obtained from the TxDb.Hsapiens.UCSC.hg38.knownGene annotation package and exported in BED format using rtracklayer. A specific gene set was used to assess enrichment of individual histone modifications. For H3K27ac enrichment, genes expressed in hiPSC-derived cardiomyocytes were identified from previously generated RNA-seq data (19). For H3K9me3, a list of zinc finger (ZNF) genes was generated by searching for genes containing “ZNF” in the HUGO Gene Nomenclature Committee (HGNC) database and downloading the corresponding HGNC gene identifiers and approved gene symbols (https://www.genenames.org/; accessed 01-20-26)(33). For H3K27me3 enrichment, genes associated with animal organ development (Gene Ontology term GO:0048513) were identified using the Harmonizome database (accessed 9-20-26)(34), based on Gene Ontology Biological Process annotations (35). Gene identifiers were mapped to the hg38 reference genome. H3K27me3 enrichment was evaluated in regions surrounding the transcription start sites (TSS) of the selected genes. For H3K36me3 enrichment analysis, genes highly expressed in human heart tissue (normalized transcripts per million [nTPM] >= 50) were identified using the rna_tissue_consensus.tsv expression data downloaded from the Human Protein Atlas (accessed 9-20-26)(36). This gene set was filtered to include genes expressed in hiPSC-derived cardiomyocytes as previously reported by Pfortmiller *et al*. (19).

Histone modification read enrichment around gene TSS was performed using the computeMatrix reference-point function from deeptools v3.5.5. The following commands were used: computeMatrix reference-point --referencePoint TSS –scoreFileName –regionsFileName hg38_genes_list.bed –-beforeRegionStartLength 5000 –afterRegionStartLength 5000 -–binSize 50 -–skipZeros —missingDataAsZero -–numberOfProcessors 8 -–outFilename *_TSS_matrix.gz. Signal was quantified across regions extending 5 kb upstream and 5 kb downstream of each TSS using 50 bp bins. Regions with zero signal across the matrix were excluded, and missing signal values were treated as zero.

#### Visualization of histone modification enrichment

Bam files and bigwig files were visualized using Integrative Genomic Viewer (IGV) (37,38).

#### Identification of enriched regions

Given that the q-value selected for MACS3 (39) can significantly change the peak numbers and quality, it was necessary to codify a method to select an appropriate q-value cutoff for each histone modification dataset. Using the cutoff analysis from MACS3, we plotted peak number, total peak length, and average peak length against q-score. The elbow method was employed to select the appropriate cutoff values based on peak number, total peak length, and average peak length for each sample. These values were then averaged, and the most lenient value was used. This resulted in the selection of q-values of 0.01 for H3K27ac and 0.001 for H3K27me3, H3K36me3, and H3K9me3.

Enriched regions, or peaks, were called on each file using MACS3 callpeak -f BAMPE -g hs --keep-dup all --nomodel --nolambda with the appropriate cutoff based on histone modification (H3K27ac q = 0.01; H3K9me3, H3K27me3 & H3K36me3 q = 0.001). Histone modification enrichment was called as narrow peaks per the recommendation of the MACS3 authors. A master peak, or master region, set was created for each histone modification by concatenating the peaks called in all samples within the same treatment and timepoint together, and merging all peaks that were adjacent or overlapping by ≥ 1 bp with BEDtools merge (40). Only merged regions present in at least two of the samples in the same treatment and timepoint were kept per condition. These newly merged regions were then combined across conditions and any overlapping regions ≥ 1 bp were merged again using BEDtools merge. This process ensured the identification of high confidence regions for each histone modification across treatments and time.

#### Fraction of reads in peaks and regions

The fraction of reads in peaks (FRiP) was generated with BEDtools intersect, counting the number of intersections between the MACS3 output of each sample and the corresponding aligned BAM files for each sample. The total number of intersections per sample was then divided by the total number of paired reads per sample. Each sample bam was also converted to a bigwig file using bamCoverage -b “$BAM” -o “$BW_OUT” --binSize 10 --normalizeUsing CPM --centerReads --numberOfProcessors 5 from deeptools version 3.5.5 (41).

#### Quantification of histone modification enrichment across samples

Subread’s featureCounts function (42) was used to quantify the number of reads in the master set of regions for each sample.

#### Filtering out low enrichment regions and outlier samples

The master region set for each histone was further filtered for downstream analysis to exclude regions with a mean log_2_ cpm value < 0 across all samples, and any regions that mapped to the X and Y chromosomes. Sample correlation, PCA analysis and QC metrics identified the following sample outliers that were removed from downstream analysis: H3K9me3 samples-Ind1_VEH_tx+0 (low FRIP, low paired read number), Ind3_DOX_tx+0 (bad fragment length distribution, high percent duplicates), and Ind5_DOX_tx+144 (bad fragment length distribution, high percent duplicates); H3K36me3: Ind1_VEH_tx+144 (low paired read number, bad fragment length distribution).

#### Identifying Differentially Enriched Regions

The edgeR-voom-limma (43,44) pipeline in R was used to identify differentially enriched regions between DOX and VEH at each treatment-time. The data was normalized using trimmed mean of M-values and linear weights were calculated with a voom transformation. Sample individual was modeled as a random variable using the duplicateCorrelation function and transformed with voom and the correlation adjustment. DOX was contrasted against VEH at each timepoint, and differentially enriched regions are defined as regions with adjusted *P* < 0.05. For each timepoint, upDERs are defined as regions with a log_2_ fold change > 0, and downDERs are defined as regions with a log_2_ fold change < 0.

#### Identifying dynamic response regions

The Cormotif package was utilized to jointly model enrichment patterns across time (45). Cormotif is a Bayesian clustering approach which identifies patterns that best fit the data and defines them as correlation motifs. We used log_2_ cpm for each H3K27ac region as input and contrasted DOX-VEH pairs across timepoints. Bayesian Information Criterion (BIC) and Akaike Information Criterion (AIC) analysis identified three motifs that best fit the H3K27ac data from a tested range of 2-10 motifs. We modified the Cormotif script to return the calculated likelihood score as ‘clustlike’. We assigned regions to motifs based on their likelihood of belonging to each motif using the clustlike value. Regions were assigned to a motif when clustlike > 0.6 for the indicated motif and < 0.5 for any other motif. A total of 118,092 regions (78.7%) were assigned to the Transient response cluster (n = 6,623), the Sustained response cluster (1,385), or the Constitutive cluster (n = 110,084).

#### Genomic annotation of response regions

To determine the gene feature distribution across H3K27ac regions, we annotated each region using the ChIPseeker annotatePeak (46,47) function and the TxDb.Hsapiens.UCSC.hg38.knownGene annotation (version 3.20.0) (Team BC, Maintainer BP (2024)). Regions were classified according to their genomic locations relative to transcription start sites, exons, introns, and intergenic regions.

We obtained a list of candidate *cis*-Regulatory Elements (cREs) from the heart-left ventricle of a female adult (53 years) from the Search Candidate *cis*-Regulatory Elements by ENCODE (SCREEN) database (48). cCREs are stratified into constitutively accessible (CA), CA-with CTCF signal (CA-CTCF), CA with H3K4me3 signal (CA-H3K4me3), CA overlapping a known transcription factor binding location (CA-TF), distal enhancer-like sequence (dELS), proximal enhancer-like sequence (pELS), promotor-like sequence (PLS), and transcription factor binding sequence (TF). A region that intersected a cRE by at least 1 bp was determined to overlap the cRE.

#### Identification of region summits

To identify one summit per region, all summits from all MACS3 peak calls were concatenated together in R. Summits were then grouped by experimental treatment-timepoint, (e.g. DOX_tx+0) and the reduce function from GenomicRanges (49) package was applied with a minimum gap width of 100 bp by group. This process resulted in a set of merged summit clusters. The summit with the highest pileup score within the cluster was chosen to represent each merged summit cluster. We next concatenated all representative summits from the merged summit clusters and used the reduce function again on those summits using a minimum gap width of 400 bp across all treatment-timepoint conditions. As before, the summit with the highest pileup score was chosen to represent each larger summit cluster. The final chosen reduced summits were intersected with regions to assign summits to each region. Because this generated many regions with more than one summit, the summit with the highest pileup score for that region was chosen as the representative summit for that region. Some regions (n = 13,898) did not get assigned a summit through this process. These regions were intersected with the original concatenated summit file. The summit with the highest pile-up score across all conditions within that region was then picked to be the representative summit. The final H3K27ac summit bed file for each region was used to create an extended-summit region by extending the range upstream and downstream of the specific summit by 200 bp to create a 401 bp extended-summit region.

#### TF motif enrichment

For TF motif enrichment we used the MEME Suite docker container (https://meme-suite.org v5.5.7) (50) with the xstreme tool (51) that performs comprehensive motif analysis on sequences which may contain motif sites anywhere throughout the given sequences. We subset the H3K27ac extended-summit regions by cluster, and performed an xstreme analysis between either the Transient or Sustained response cluster compared to the Constitutive cluster. The following settings were used: --time 640 --streme-totallength 10000000 --meme-searchsize 100000 --desc description --dna --evt 0.05 --minw 6 --maxw 25 --align center --meme-p 8 --meme-mod zoops --m motif_databases/JASPAR/JASPAR2024_CORE_vertebrates_non-redundant_v2.meme.

#### Repeat element enrichment

The repeatmasker track (rmsk) for the hg38 human genome was downloaded as a .txt file from the UCSC table browser (09-11-25)(52,53). The table was filtered to include only repeats found on autosomes. A unique repeat identifier was added to each repeat using the columns genoName, start, end, and id. H3K27ac extended-summit regions were intersected with the rmsk file to find the repeats which overlap each extended region by > 1 bp. TE enrichment was calculated using the repNames category, excluding those repNames categorized as subfamilies from the Low_complexity, Simple_repeat, or Satellite classes and those subfamilies with less than 10 instances. Extended-summit regions were grouped by Constitutive, Transient or Sustained and the total number of regions overlapping each subfamily instance was counted. A fisher’s exact test was performed for each subfamily repName comparing the number of regions with an instance vs the number of regions without an instance between the Transient or Sustained response cluster and the Constitutive cluster. The *P* value was adjusted using the Benjamini-Hochberg multiple testing correction. An adjusted *P* < 0.01 was considered as significantly enriched.

#### Overlap of response regions with chromatin accessibility data

ATAC-seq data were obtained from Matthews *et al*. (17). Differentially accessible regions (DARs) between DOX and VEH following 24 h of treatment and constitutively accessible regions (CARs) as defined in the original manuscript were intersected with H3K27ac regions using the Genomic Ranges package in R (49). Genomic regions sharing at least 1 bp were considered overlapping.

#### P53 motif analysis

To determine p53 half-site motif location and number, the position weight matrix (PWM) of the half-motif was obtained from Wang *et al*. (54). We converted the PWM to meme format in R. The canonical p53 motif was obtained from the JASPAR2024 CORE vertebrates non-redundant motif, MA0106.1. Complete genomic sequences of all MER61E and LTR10E instances were independently scanned for both motifs using FIMO (Find Individual Motif Occurrences) with a *P* value threshold of 1×10^-4^ (fimo --oc $TARGET_OUT --thresh 1e-4 $TP53_MOTIF $TARGET).

Consensus sequences for MER61E (DF000000887) and LTR10E (DF000000396) were obtained from the Dfam database (55,56) and scanned for p53 half-site motifs using FIMO with a *P* threshold of 1×10^-4^. We found three p53 half-site motifs in the MER61E consensus, Site A is at 115-124 nt; Site B is at 126-135 nt, and Site C is at 177-186 nt; however no p53 half-site motifs were found in the LTR10E consensus. To align the MER61E and LTR10E copies to their consensus sequence, genomic coordinates of individual copies were obtained from Repeatmasker annotations on the hg38 human reference genome. Sequences corresponding to individual TE copies were extracted and oriented according to their annotated strands. Individual TE sequences were aligned to their respective Dfam consensus sequences using the Bioconductor pwalign package in R (Aboyoun P, Gentleman R (2024). _pwalign: Perform pairwise sequence alignments_. doi:10.18129/B9.bioc.pwalign <https://doi.org/10.18129/B9.bioc.pwalign>, R package version 1.2.0, <https://bioconductor.org/packages/pwalign>.). Pairwise sequence alignments were performed using local and global-local alignment approaches to accommodate sequence divergence, insertions, deletions, and truncated TE copies.

Nucleotide-level coordinate mappings between each genomic TE copy and its corresponding consensus sequence were generated from the pairwise alignments. These mappings were used to project predicted p53 half-site locations, previously identified using FIMO, from individual TE sequences onto their respective consensus sequences. Each nucleotide within a predicted p53 half-site was evaluated for its correspondence to a consensus position. Motifs were classified as fully mapped, partially mapped, or unmapped according to the number of motif nucleotides successfully aligned to the consensus. Fully mapped motifs were further distinguished as contiguous or discontinuous based on whether their mapped positions were consecutive within the consensus sequence. These mappings were used to characterize the distribution and conservation of predicted p53 half-sites among MER61E and LTR10E copies.

Following alignment of individual LTR10E copies to the consensus sequence, regions of recurrent p53 half-site localization were identified. Regions were defined as broader intervals of the consensus sequence encompassing clusters of nucleotide positions where greater than 5% of aligned LTR10E copies with sequence coverage contained a predicted p53 half-site motif. Three regions meeting this criterion were identified and designated Region A (150-175 nt), Region B (210-250 nt), and Region C (380-415 nt). Individual copies of LTR10E were then classified according to the presence or absence of predicted p53 half-sites within each region.

#### P53 ChIP-seq analysis

TP53 ChIP-seq peaks from HepG2 cells were obtained from the ENCODE portal (ENCSR980EGJ; ENCFF687JDU)(57,58). These peaks were intersected with MER61E and LTR10E instances, and regions sharing at least 1 bp were considered overlapping.

#### Chromatin state classification

Chromatin states were identified from the four histone modifications (H3K27ac, H3K36me3, H3K27me3 and H3K9me3) using ChromHMM (v1.27)(59). Individually aligned BAM files were binarized using the BinarizeBam command with a genomic bin size of 200 bp. Samples corresponding to the same histone modification, treatment, and timepoint were assigned a common cell–mark label during modeling, allowing ChromHMM to jointly model treatment- and timepoint-specific histone modification tracks. Chromatin state models containing 4–16 states were trained using the LearnModel command with the default information-based initialization strategy. Model parameters were estimated from genomic bins across all treatment- and timepoint-specific binarized datasets, including bins lacking detectable enrichment for all four histone modifications. The upper limit of 16 states was determined by the maximum number of possible binary combinations (2^4^) of the four histone modifications, as the information-based initialization strategy does not support models containing more states than observed mark combinations (59). We used Akaike Information Criterion (AIC) and Bayesian Information Criterion (BIC) to evaluate model fitness. Among the models evaluated, the 16-state model yielded the lowest AIC and BIC values and was therefore selected for downstream analyses. Each 200 bp genomic bin was assigned to one of 16 chromatin states based on the maximum posterior probability of state membership, calculated using the learned model parameters. No minimum posterior probability threshold was applied for chromatin state assignment. Emission probabilities represent the probability of observing a given histone modification conditional on membership in a particular chromatin state. Chromatin states were subsequently assigned functional annotations based on their histone modification emission probabilities and genomic features not included in the training module. Enrichment profiles of data sets not included in ChromHMM were obtained using the OverlapEnrichment function. Coordinates for KZFP genes were obtained from (7,60).

To find the dominant state for all H3K27ac regions, segmentation files for each treatment-timepoint condition were intersected with the H3K27ac regions. The proportion of each state was calculated by summing the total number of bp of each state across the region and dividing by the total number of bp within the region. The state with the highest proportion of the region was chosen as the representative state for each treatment-timepoint. The change of representative state is displayed with a Sankey plot using ggplot2 geom_flow from the package ggalluvial v0.12.5 (https://github.com/corybrunson/ggalluvial) in R.

### Reagents

Antibodies, oligonucleotides, and reagents and chemicals, including manufacturers and catalog numbers, are provided in Table S1.

### Biological resources

Cell lines used in this study are provided in Table S1.

### Statistical analyses

All statistical analyses were performed using R version 4.4.2 (61). Differential histone modification enrichment was performed using a linear model and multiple testing correction applied using the Benjamini-Hochberg method (adjusted *P* < 0.05). H3K27ac regions were classified into response clusters using a probability of a region belonging to that cluster of p > 0.6 and a probability < 0.5 of being assigned to all other clusters. Fisher’s exact tests were used to determine TE enrichment in response regions compared to constitutive regions together with multiple-testing correction. Chi-square tests were used to determine feature enrichment in Transient response MER61E and LTR10E elements compared to non-Transient response elements.

### Novel programs, software, algorithms

All custom scripts are available at https://mward-lab.github.io/Matthews_DOX_TE_2026/ made possible by the workflowr package (62).

### Web sites, database referencing

Databases used in this study are provided in Table S1.

## Results

### DOX induces chromatin changes in cardiomyocytes

We differentiated iPSCs from two females and three males into iPSC-CMs. The majority of iPSC-CMs express the cardiac-specific marker cardiac troponin T across individuals indicating the successful generation of cardiomyocytes (median proportion = 90.1%; Table S2). To measure the chromatin response to, and recovery from, a DNA damaging stimulus, we treated iPSC-CMs with a sub-lethal dose of DOX (0.5 μM) and a matched vehicle (VEH) control for 24 hours, and collected cells immediately post treatment (tx+0), and following 24 and 144 hours of recovery from treatment (tx+24 and tx+144; Figure 1A). This sub-micromolar dose of DOX induces DNA double-strand breaks though interactions with the TOP2B protein, without causing widespread cellular effects (63). This treatment regime elicits expression of the gamma H2AX DNA double-strand break marker while preserving cell viability, and induces thousands of gene expression changes including DNA damage response genes and p53 targets that persist or return to baseline following recovery (19). To identify regulatory regions activated in response to DNA damage, we performed CUT&Tag for the histone modification, H3K27ac, in treated iPSC-CMs. The data set includes 30 samples representing the DOX and VEH treatment groups collected at three timepoints in five individuals.

**Figure 1:**
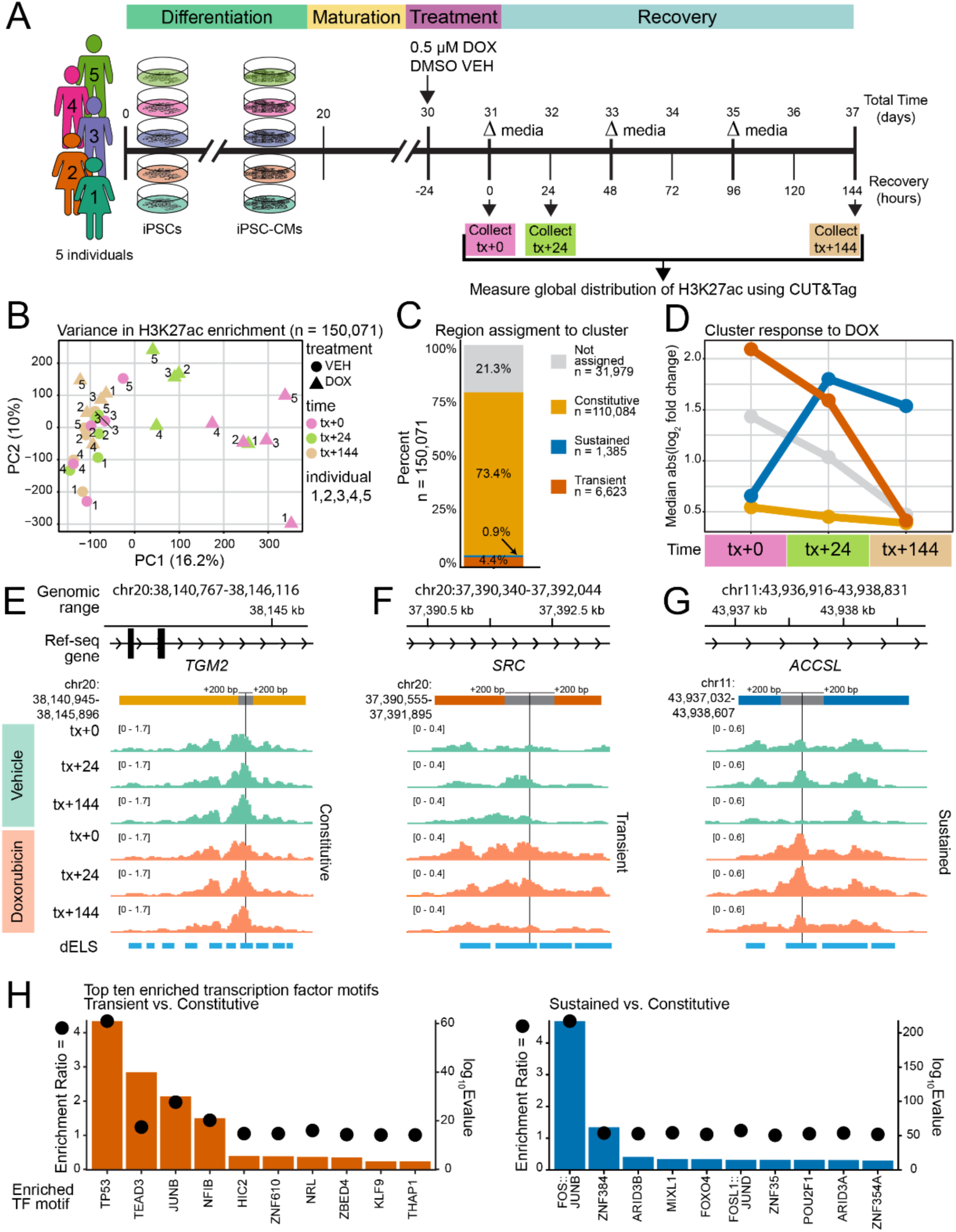
DNA damage induces chromatin changes. **(A)** Experimental design of the study. iPSCs derived from two females and three males were differentiated into cardiomyocytes. iPSC-CMs were treated for 24 hours with 0.5 μM Doxorubicin (DOX) and a Vehicle control (VEH) then collected immediately following treatment (tx+0), after 24 hours of recovery (tx+24), and after 144 hours of recovery (tx+144) for H3K27ac profiling by CUT&Tag. **(B)** Principal component analysis of H3K27ac enrichment across 30 samples from five individuals (1, 2, 3, 4, 5) from two treatments (DOX: triangles, VEH: circles) at three timepoints (tx+0: pink; tx+24: green; tx+144: tan). Data is representative of log_2_ cpm values of 150,071 regions. **(C)** Classification of H3K27ac-enriched regions into clusters: Constitutive cluster (gold), Transient response cluster (orange), Sustained response cluster (blue) and unassigned regions (grey). **(D)** Median absolute log_2_ fold change (DOX vs. VEH) at H3K27ac regions in each cluster over time. **(E)** Example of an H3K27ac region classified as a Constitutive region. Vertical line represents the summit of the region. dELS: distal enhancer-like sequence. **(F)** Example of an H3K27ac region classified as a Transient response region. **(G)** Example of an H3K27ac region classified as a Sustained response region. **(H)** Enrichment of transcription factor motifs in Transient response regions compared to Constitutive regions. Left axis displays enrichment ratio as calculated by XSTREME (data represented as circles). Right axis displays significance of enrichment (–log_10_(E-value); data represented as bars). **(I)** Enrichment of transcription factor motifs in Sustained response regions compared to Constitutive regions as in (H).

The number of DNA fragments derived from paired-end CUT&Tag sequencing reads that map uniquely to the nuclear genome is similar across timepoints and treatments (Figure S1; Table S3). The bulk of the data have fragment length distributions enriched ∼180 bp corresponding to nucleosomal length DNA (Figure S2), and show both global and local enrichment at transcription start sites (Figure S3 and S4). We identified genomic regions enriched for H3K27ac in each

sample and observed a similar number of enriched regions across treatments (median = 147,896; Figure S5; Table S3), and a similar fraction of paired reads located in enriched regions (median = 0.54 across treatments; minimum = 0.35; Figure S6). We combined reproducible H3K27ac-enriched regions across samples and counted the number of reads in this set of 150,071 regions in each sample. DOX treatment time is the major driver of variation in the data (Figure 1B; Figure S7), while the second component of variation is associated with the individual and sex from which the samples were derived. Samples cluster largely by treatment type when correlating the read counts in H3K27ac regions across samples (Figure S8).

In order to identify chromatin regions where the level of H3K27ac enrichment differs between DOX and VEH treatments, we performed a pairwise differential enrichment analysis at each timepoint. We identified tens of thousands of differentially enriched regions (DERs) following DOX treatment, thousands at the first recovery timepoint and a handful at the second recovery timepoint (tx+0: 13,935 downDERs and 11,590 upDERs; tx+24: 8,070 downDERs and 8,287 upDERs, and tx+144: 22 downDERs and 4 upDERs; Figure S9; Table S4-6). To compare DOX responses over time, we jointly modeled the data across treatments and time. We determined that three clusters represent the predominant patterns in the data accounting for 79% of H3K27ac regions (Figure S10A). These clusters correspond to regions that do not respond to DOX at any time point (‘Constitutive’; n = 110,084; Figure 1C; Table S7), regions that respond in all timepoints (‘Sustained response’; n = 1,385), regions that respond and return to baseline levels by the latter recovery timepoint (‘Transient response’; n = 6,623), and regions that cannot be confidently assigned to one of the defined clusters (‘unassigned’; n = 31,979; Figure S10B-E). The treatment response magnitude, measured by log_2_ fold change between VEH and DOX derived from the pairwise analysis, is consistent over time for the Constitutive cluster (Figure 1D and E). Transient response regions respond strongly at tx+0 then decrease in response magnitude over time, while Sustained response regions show a heightened response at tx+24 that is largely sustained at tx+144 (Figure 1D, F and G). Unassigned regions tend to follow the same pattern as the Transient response cluster but with a lower magnitude of effect. Both Transient and Sustained response regions tend to be located further away from promoters compared to Constitutive regions suggesting that they may serve as distal enhancers in response to DNA damage (Figure S11A). Indeed, the response regions are more often classified as distal enhancer elements in heart left ventricle tissue than the Constitutive regions (Figure S11B)(48).

To identify potential transcriptional regulators associated with the response, we tested for transcription factor motif enrichment within a 400 bp window around the summit of regions in the Transient and Sustained response clusters compared to the Constitutive cluster. The Transient response cluster is most enriched for p53 motifs (followed by TEAD3 and JUNB), while the Sustained response cluster is most enriched for FOS::JUNB motifs (followed by ZNF384 and ARID3B; Figure 1H). p53 is a well-known DNA damage responsive transcription factor, and AP-1 complex factors are broad stress-responsive transcription factors. These results suggest that there are substantial changes in the landscape of H3K27ac in response to DNA damage and that these changes coincide with known mediators of stress responses.

### MER61E and LTR10E ERV elements are enriched in transient response regions

To investigate TE-associated chromatin dynamics in response to DNA damage, we tested for enrichment of all TE families in the Transient and Sustained response clusters compared to the Constitutive cluster. We identified a strong enrichment of the primate-specific ERV1 elements MER61E and LTR10E in the Transient response cluster (FDR < 0.01; Fisher’s exact test; Figure 2A). Related family members (LTR10B2, LTR10B1, MER61C, MER61D) and MLT1H and HERVIP10B3-int ERVs are also enriched (Figure 2A). TE enrichment in the Sustained response cluster is weaker, with only marginal enrichment of the Tigger7 and MER44B DNA transposons. TEs that are enriched in the Transient and Sustained response clusters show the expected H3K27ac response to DOX across time (Figure 2B). Similarly, while there is weak H3K27ac signal across these ERVs in the VEH samples across timepoints, there is strong H3K27ac signal in the center of these elements in the DOX tx+0 samples that decreases at tx+24 and returns close to levels observed in the VEH-treated cells at tx+144 (Figure 2C). Comparing the distributions of all seven MER61 family members and all nine LTR10 family members across response categories, identifies MER61E and LTR10E as the most represented family members in the Transient response regions as expected based on the enrichment results (Figure 2D-E).

**Figure 2:**
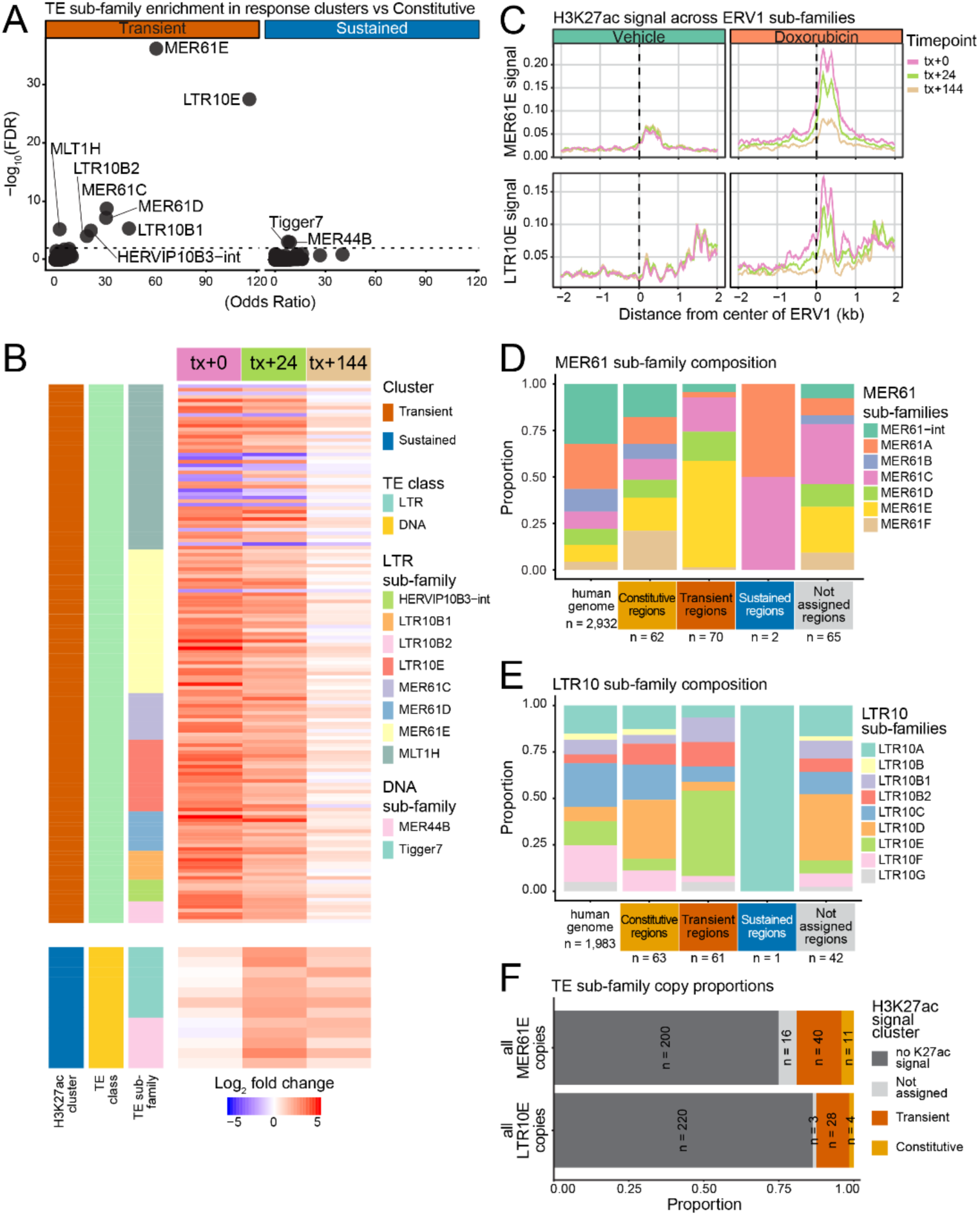
MER61E and LTR10E ERV1 elements are enriched in Transient response regions. **(A)** Enrichment of TE families in Transient and Sustained H3K27ac response regions compared to Constitutive regions. **(B)** Log_2_ fold change in H3K27ac between DOX- and VEH-treated cells at TE families enriched in Transient and Sustained response regions. Each row represents an individual TE instance overlapping an H3K27ac region. **(C)** Aggregated H3K27ac signal at each timepoint in VEH- and DOX-treated cells at all annotated MER61E and LTR10E instances. **(D)** Proportion of MER61E family members annotated in the human genome and contained within Constitutive regions, Transient response regions, Sustained response regions and unassigned regions. **(E)** Proportion of LTR10E family members annotated in the human genome and contained within Constitutive regions, Transient response regions, Sustained response regions and unassigned regions. **(F)** Classification of all MER61E and LTR10E instances as Constitutive, Transient, Unassigned or not H3K27ac-associated based on the overlap with the annotated H3K27ac regions. None of these elements are classified as Sustained response.

Of the 267 MER61Es annotated in the genome, 40 are assigned to the Transient response cluster (39/40 are upregulated in response to DOX), 11 are assigned to the Constitutive cluster, 0 are assigned to the Sustained response cluster, 16 are associated with H3K27ac but not assigned to a cluster, and 200 are not associated with H3K27ac at any timepoint. (Figure 2F; Table S8). The elements without H3K27ac could either not be marked by this modification or be associated with multi-mapping H3K27ac reads that were discarded given our inability to confidently assign a location to them. Of the 255 LTR10Es annotated in the genome, 28 are assigned to the Transient response cluster (28/28 are upregulated in response to DOX), 4 are assigned to the Constitutive cluster, 0 assigned to the Sustained response cluster, 3 are not assigned to a cluster, and 220 are not associated with H3K27ac (Figure 2F; Table S9). These results suggest that MER61E and LTR10E ERVs become selectively and acutely activated in response to DNA damage in post-mitotic cells.

### MER61E and LTR10E ERV elements show increased chromatin accessibility in response to DNA damage

To determine whether the MER61E and LTR10E families that show increased H3K27ac in response to DNA damage are associated with increased chromatin accessibility, we integrated chromatin accessibility information derived from ATAC-seq data from iPSC-CMs treated with DOX and VEH for 24 hours (17). We find that H3K27ac-enriched regions that respond to DOX have a higher proportion of chromatin regions that are classified as being differentially accessible in response to DOX compared to Constitutive regions (Figure 3A). We next tested for enrichment of all TE families in differentially accessible chromatin regions compared to constitutively accessible regions. Both LTR10E and MER61E are enriched in this set – LTR10E has the highest enrichment odds ratio of all TE families and MER61E is the third most significantly enriched TE based on adjusted p-value (Figure 3B). We next compared the relationship between H3K27ac enrichment and chromatin accessibility at all MER61Es and LTR10Es that overlap these features. There is a significant correlation between the H3K27ac response at tx+0 and the chromatin accessibility response at 24 hours (MER61E r^2^ = 0.43, LTR10E r^2^ = 0.79; *P* <0.001; Figure 3C). These results demonstrate that MER61E and LTR10E elements are associated with concordant chromatin accessibility and histone modification changes in response to DOX.

**Figure 3:**
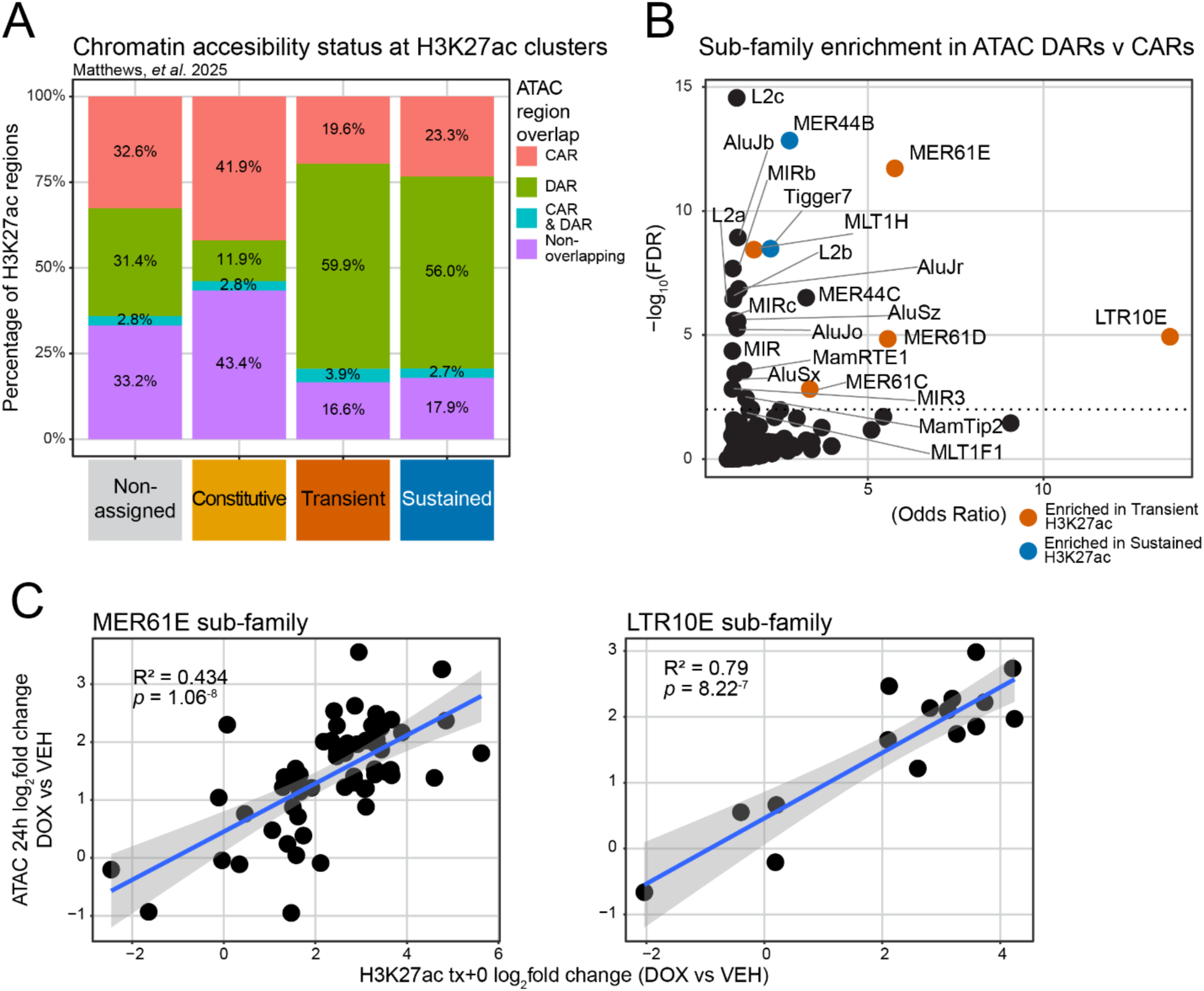
Transiently-responsive MER61E and LTR10E elements associate with increased chromatin accessibility. **(A)** Proportion of regions in H3K27ac clusters that overlap with regions that are classified as differentially accessible (DAR) between DOX and VEH or constitutively accessible (CAR) following 24 hours of DOX treatment as determined by ATAC-seq (17). **(B)** Enrichment of TE families in DARs compared to CARs. TEs that are significantly enriched in the H3K27ac-determined Transient (orange) and Sustained (blue) response regions are shown. **(C)** Correlation between the H3K27ac response (DOX vs. VEH) at tx+0 and the chromatin accessibility response (DOX vs. VEH) at MER61E elements. **(D)** As in (C) for LTR10E elements.

### Transiently-responsive MER61E and LTR10E elements associate with p53 transcription factor motifs

Both MER61E and LTR10E have previously been shown to be associated with DNA damage-induced p53 binding in cancer cells (54). We therefore tested for the presence of the p53 motif in MER61E and LTR10E response clusters. Given the small number of elements in each response category we compared p53 motif enrichment in transiently-responsive MER61E (n = 40) and LTR10E (n = 28) elements to all other elements in these subfamilies that are not annotated as transient response elements. We find that both transient response sub-families are enriched in p53 full sites compared to non-transient response elements (Chi-square test; *P* < 0.05; Figure 4A-B). The canonical p53 motif consists of two decamers; however the motif can exist as a half-site. It has previously been shown in lymphoblastoid cell lines that many DOX-associated p53 binding sites contain p53 half-sites in the absence of p53 full sites (64). We therefore tested for enrichment of p53 half-sites in transiently-responsive MER61E and LTR10E elements. p53 half-sites are enriched in transiently-responsive MER61E sites (*P* < 0.05; Figure 3C). This corresponds to 39/40 Transient MER61E elements harboring a p53 half-site. The proportion of LTR10E elements with p53 half-sites is similar between Transient and non-transient elements suggesting differences in p53 motif architecture between the two ERV sub-families (Figure 4D). To investigate whether these motif-associated elements have any evidence for being bound in human cells we incorporated p53 ChIP-seq data from HepG2 cells (57). We find that both transiently-responsive MER61E and LTR10E elements are enriched for p53 binding compared to non-transiently responsive elements (*P* < 0.05; Figure 4E-F). We further investigated the association between the presence of p53 half-sites and the responsiveness to DNA damage. We aligned all 267 MER61E elements, stratified by DNA damage response cluster, to the consensus sequence and then searched for the presence of p53 half-sites (55,56). We observe that the majority of Transient response MER61E elements have at least one of three p53 half-site motifs annotated in the consensus sequence (Figure 4G-H). The LTR10E consensus sequence does not contain p53 half-site motifs but most individual instances of Transient LTR10E elements contain p53 half-sites (Figure G-H). Together, these results suggest that the DNA damage response factor p53 associates with ERV1s that are transiently activated in response to DNA damage.

**Figure 4:**
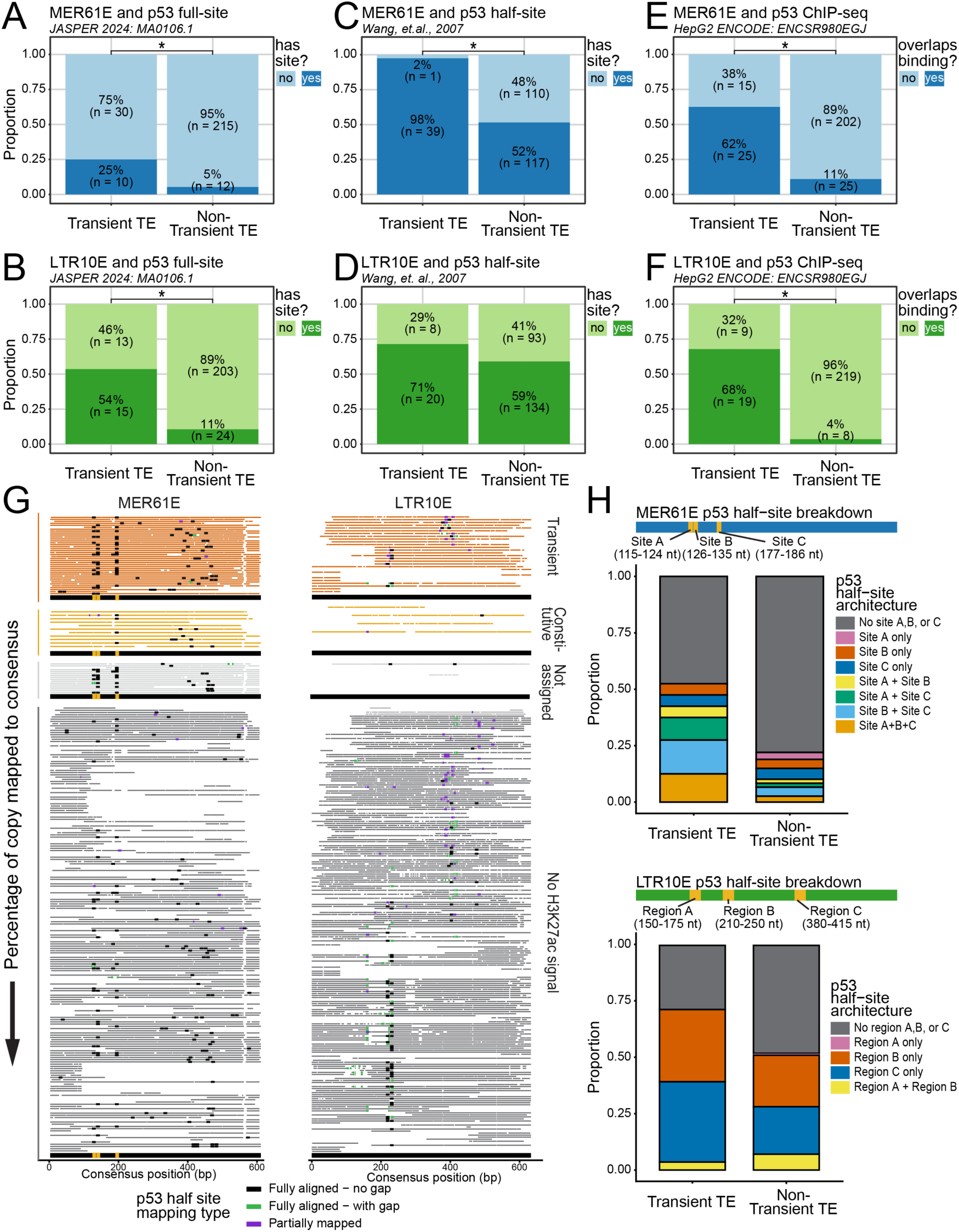
Transiently-responsive MER61E and LTR10E elements are enriched for p53 motifs. **(A)** Enrichment of p53 motifs in Transiently-responsive MER61E elements compared to all other MER61E elements. **(B)** Enrichment of p53 motifs in Transiently-responsive LTR10E elements compared to all other LTR10E elements. **(C)** Enrichment of the p53 half-site motif in Transiently-responsive MER61E elements compared to all other MER61E elements. **(D)** Enrichment of the p53 half-site motif in Transiently-responsive LTR10E elements compared to all other LTR10E elements. **(E)** Enrichment of p53-bound regions in Transiently-responsive MER61E elements compared to all other MER61E elements. **(F)** Enrichment of p53-bound regions in Transiently-responsive LTR10E elements compared to all other LTR10E elements. **(G)** Alignment of all annotated MER61E and LTR10E elements to the consensus sequence ordered by percentage of total alignment of the element to the consensus and stratified by H3K27ac response category. Fully aligned p53 half-sites with no gap are indicated in black, fully aligned p53 half-sites with a gap are indicated in green, and partially aligned p53 half-site motifs are indicated in purple. **(H)** Proportion of Transient MER61E elements and non-Transient MER61E that have any combination of p53 Site A, Site B, and/or Site C and the proportion of Transient LTR10E elements and non-Transient LTR10E elements that have any combination of Region A, Region B, and/or Region C where the region represents an area of the consensus where >5% of aligned copies contain a p53 half-site binding motif nucleotide. Region A is from 150-175 nt of the consensus sequence, Region B is between 210-250 nt of the consensus sequence and Region C is from 380-415 nt of the consensus sequence.

### MER61E and LTR10E are de-repressed in response to DNA damage

A subset of MER61E and LTR10E elements are transiently activated by DNA damage based on the acquisition of the active histone modification H3K27ac and the presence of p53 motifs. We next asked whether this activation resulted in a reprogramming of the chromatin landscape more broadly. To answer this question, we generated CUT&Tag data for three additional histone modifications from the same experimental samples used to profile H3K27ac, resulting in an additional 90 CUT&Tag samples (Figure 5A). We obtained data for the heterochromatin-associated repressive mark H3K9me3, the polycomb-mediated repressive mark H3K27me3, and the active transcription associated-mark H3K36me3. For each of the three histone modifications, there are similar numbers of fragments and fragment length distributions across treatments and time (Figure S12-13). These modifications show the expected distribution at individual genomic loci and global enrichment across the genome – H3K9me3 at ZNF genes, H3K36me3 across genes expressed in iPSC-CMs, and H3K27me3 at developmental genes (Figure S14-15). We identified genomic regions enriched for H3K9me3, H3K27me3 or H3K36me3 in each sample and observed a similar number of enriched regions across treatments for each mark (median H3K27me3 = 111,922-118,226 across treatments, median H3K9me3 = 79,996-94,419 across treatments, median H3K36me3 = 103,106-135,548 across treatments; Figure S16), and a similar fraction of reads in regions for each modification (Figure S17). We combined enriched regions for each histone modification and counted the number of reads in each region for each sample

**Figure 5:**
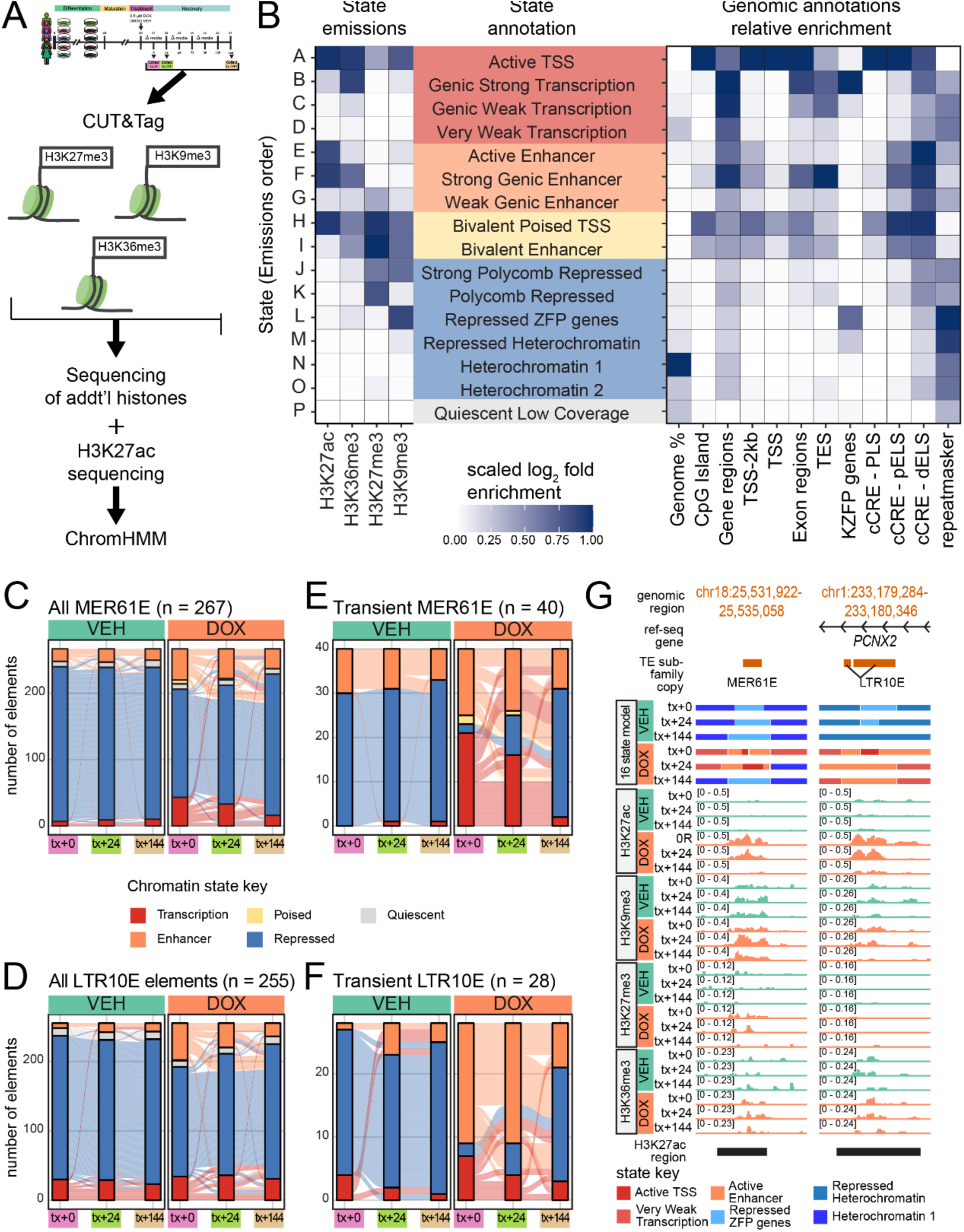
MER61E and LTR10E are de-repressed in response to DNA damage. **(A)** Study design to obtain chromatin states from H3K36me3, H3K27me3 and H3K9me3 CUT&Tag data collected from the same samples used for the H3K27ac experiments depicted in Figure 1. **(B)** Scaled log_2_ fold change of enrichment for each histone modification in each of the 16-defined emission states. Enrichment of genomic annotations in each state was used to annotate each state. TES: Transcription end site; KZFP: KRAB Zinc finger gene; cCRE PLS: candidate *cis*-regulatory element promoter-like sequence defined by the SCREEN database (48), pELS: proximal enhancer-like sequence, dELS: distal enhancer-like sequence. **(C)** All 267 MER61E elements that overlap one of five collapsed chromatin states (Transcription-associated: red; Enhancer-associated: orange; Repression associated: blue; Poised: yellow and Quiescent: grey). The state associated with each element instance is shown at each timepoint in the VEH- and DOX-treated groups. **(D)** As in (C) for LTR10E. **(E)** As in (C) for MER61E elements that are classified as Transient response elements. **(F)** As in (C) for LTR10E elements that are classified as Transient response elements. **(G)** Examples of a MER61E and LTR10E element that are activated in response to DOX. State annotations in each treatment are shown as well as the underlying histone modification signal for H3K27ac, H3K9me3, H3K27me3 and H3K36me3 in VEH- and DOX-treated cells at each timepoint.

(H3K9me3 = 218,647 regions, H3K27me3 = 150,464 regions, H3K36me3 = 186,724 regions). Similar to the H3K27ac data, DOX treatment time is the major driver of variation in the H3K9me3 and H3K36me3 data, whereas the individual from which the sample derived is the major driver in the H3K27me3 data suggesting minimal DNA damage effects on this modification (Figure S18-19).

We next tested whether there is a change in the level of enrichment for each histone mark between DOX and VEH at each timepoint. We find fewer than 10% of histone-enriched regions change in response to DOX, with H3K9me3 being the most treatment responsive (Figure S20; Table S10-18). We identified thousands of DERs following DOX treatment for H3K9me3 and H3K36me3 and tens for H3K27me3 (H3K36me3 tx+0: 1,541 downDERs and 1,097 upDERs; tx+24: 209 downDERs and 354 upDERs, and tx+144: 2 downDERs and 0 upDERs; H3K27me3 tx+0: 8 downDERs and 7 upDERs; tx+24: 4 downDERs and 3 upDERs, and tx+144: 0 downDERs and 0 upDERs; H3K9me3 tx+0: 2,530 downDERs and 17,819 upDERs; tx+24: 10 downDERs and 538 upDERs, and tx+144: 0 downDERs and 0 upDERs).

To capture global chromatin landscapes, we then segmented the genome into different chromatin states based on the signal of the four histone modifications across treatments, time and individuals using ChromHMM (11). A 16-state model best captured our data and includes repressive and active states (Figure S21A). These states are labelled based on the enrichment in different genomic features including CpG islands, transcription start sites, KZFP genes, and *cis*-regulatory elements identified in heart tissue (Figure 5B), and show broadly similar profiles across treatments (Figure S21B).

We collapsed the 16 chromatin states into five super-states: ‘transcription’ (states A-D), ‘enhancer’ (states E-G), ‘poised’ (states H-I), ‘repressed’ (states J-O) and ‘quiescent’ (state P) and overlaid all annotated MER61E (n = 267) and LTR10E (n = 255) elements. The majority of MER61Es and LTR10Es are in the repressed state across treatments and time (Figure 5C-D). However, when we consider the 40 MER61Es and 28 LTR10Es that are contained within the Transient response cluster, we observe increasing levels of repression in DOX-treated samples during treatment recovery with consistent levels of repression in the VEH-treated samples (Figure 5E-F). These results suggest that DNA damage transiently alters the chromatin landscape at a subset of MER61E and LTR10E ERV elements.

## Discussion

LTRs comprise approximately 9% of the human genome (4). Many of these elements are repressed by epigenetic modifications but can also act as enhancers in specific contexts (65–67). To understand the interplay between these opposing features, we perturbed the genome by inducing DNA damage, and measured changes in the chromatin landscape. We identified thousands of genomic regions that show altered levels of H3K27ac in response to DNA damage. These response regions can be classified into transient response regions and sustained response regions. Primate-specific ERV1 sub-families MER61E and LTR10E are enriched amongst regions that transiently change in response to DNA damage compared to those that are constitutively active. There are few, minimally enriched TEs in sustained response regions suggesting limited epigenetic memory of the DNA insult. Transiently-activated ERV1s are enriched for p53 binding motifs, and are located in repressive chromatin states in the absence of DNA damage, suggesting DNA damage-dependent chromatin rewiring.

Primate-specific MER61E and LTR10E ERV1 elements are enriched in genomic regions transiently associated with increased H3K27ac in response to DNA damage. Compared to all annotated MER61E and LTR10E instances, transiently activated MER61E and LTR10E elements are enriched for p53 transcription factor motifs. It is well established that these TE types contain p53 sequence motifs that are bound by p53 in cancer cells (54,68). Wang *et al*. reported that 35% of MER61Es contain a p53 motif and 27% of LTR10Es, compared to 0.47% of all ERVs, supporting the strong enrichment of these sub-families in our data (54). MER61E and LTR10E instances that are associated with p53, have the ability to act as enhancer elements in both colorectal and liver cancer cells, suggesting a potential gene regulatory role (69).

In line with a potential regulatory role of ERV1s, we found a handful of transiently activated ERV1 elements that are near genes implicated in the transcriptional response to stress. For example, the closest gene to one transiently activated MER61E element instance is *NCR3LG1*, which encodes the B7H6 protein that is upregulated by the integrated stress response (70). The expression of *NCR3LG1* is upregulated in response to DOX at tx+0 and tx+24 but not tx+144 consistent with the H3K27ac pattern at the nearby MER61E element (19). Similarly, the gene encoding vimentin, which protects fibroblasts from DNA damage during migration, is the closest gene to another transiently activated MER61E element (71). Vimentin expression is upregulated at tx+24 but returns to baseline levels at tx+144 (19). When considering all genes near transiently activated MER61E and LTR10E elements, regardless of gene expression response to DNA damage, we did not find enrichment of any biological pathways amongst these genes. This suggests that these transiently-activated TEs do not drive a DNA damage-associated gene regulatory network. This is in line with other studies indicating that p53 binds to MER61E and LTR10 family members but has little impact on nearby gene expression (72), and that while there are DNA damage induced TE-derived promoters, these promoters do not correspond to DNA damage response genes (73). It has been suggested that while some of these TEs may contain regulatory modules, others may contain p53 motifs to serve as decoy binding sites to modulate the stress-induced p53 response (54).

MER61E elements are enriched for both p53 full sites, consisting of two decameric half-sites, and p53 half-sites, while LTR10E elements are enriched only for full p53 sites compared to family members that do not transiently activate, suggesting different evolutionary trajectories to the acquisition of p53 sites in these elements. The p53 protein typically binds to the full p53 motif as a tetramer, and the half-site as a dimer, which implies that there may be different consequences of p53 binding at these different motif types (74). Properties of p53 sequence motifs can affect functional outcomes. For example, DNA flexibility around p53 response elements can distinguish genes responding early and late to DNA damage (75). The p53 motif architecture is therefore complex in these TE sub-families as it is at sites across the genome.

Transiently activated MER61E and LTR10E elements, defined by H3K27ac enrichment, are also enriched amongst regions that show increased chromatin accessibility in response to DNA damage suggesting a remodeling of the chromatin landscape (17). These ERV1 elements are also located in genomic regions that are differentially accessible in response to p53 activation in cancer cells, and drive TE-derived transcript expression under DNA damage conditions (73). These effects appear specific to the induction of p53. For example, while LTR10 family members LTR10A and LTR10F are enriched in cancer-specific open chromatin regions and associated with AP-1 transcriptional regulation, LTR10E elements are not (22).

To test the effects of DNA damage on chromatin more broadly, we generated a chromatin state map across the genome for VEH- and DOX-treated cardiomyocytes by collecting CUT&Tag data for H3K36me3, H3K9me3 and H3K27me3. Using these maps, we show that MER61E and LTR10E elements are typically located in repressive chromatin states but develop features of active chromatin upon DNA damage, and return to their repressive baseline state following recovery from damage. LTR elements are recognized by KRAB-ZNF genes that target specific family members for silencing in a sequence-specific manner. Following TE targeting, KRAB-ZNFs recruit repressive histone modification machinery including the SETDB1 histone methyltransferase that deposits the H3K9me3 methylation mark (76). The MER61E subfamily is targeted by ZNF680 and ZNF780A (77). LTR10Es are not targeted by known KRAB-ZNF genes. ZNF780A RNA expression is downregulated at tx+0 and then returns to baseline levels over time, while ZNF680 follows the same pattern but with a smaller magnitude of effect (19). This suggests that DNA damage transiently decreases the expression of specific ERV repressors, which could lead to the observed transient de-repression of specific TE subfamilies. The malleability of the epigenetic status of primate-specific ERV1 elements has previously been shown. Targeted inhibition of chromatin modifying enzymes that impact DNA methylation and histone modifications results in de-repression of specific TEs and activation of their expression (78). It is the evolutionary recent, primate-specific TEs that show the largest changes in DNA methylation-mediated repression in cancer cells compared to healthy cells (8). Interestingly in cancer cells, HERV activation activates KRAB-ZNF expression suggesting a dynamic regulatory axis between TEs and their repressors (79).

We conducted our study in healthy post-mitotic cardiomyocytes. These cells are relevant for studying the DNA damaging effects of DOX given the cardiotoxicity associated with this chemotherapeutic (18). Healthy mitotic cells that are also undergoing DNA replication may show different chromatin responses to DNA damage. However, we identify many parallels with cancer cells suggesting broad effects of DNA damage on the TE-associated chromatin landscape. We studied TE activation using uniquely-mapping reads from short-read CUT&Tag experiments to confidently assign reads to TEs. However, this approach limits our ability to study evolutionarily recent TEs that are highly repetitive and difficult to be distinguished. There may well be additional primate-specific TEs that also contribute to the DNA damage response that cannot be detected in our system.

In summary, to study the TE-associated chromatin landscape following treatment and recovery from a DNA damaging agent in human cardiomyocytes, we profiled H3K27ac, H3K36me3, H3K27me3 and H3K9me3 in five individuals at three timepoints in response to either VEH or DOX treatment. We identified a transient activation of MER61E and LTR10E primate-specific ERV1 elements that contain transcription factor motifs for the DNA damage-associated factor p53. Our results suggest that cellular stress can reveal latent, dynamic regulatory potential at evolutionarily young human TEs.

## Data availability

All CUT&Tag data have been deposited in the Gene Expression Omnibus (www.ncbi.nlm.nih.gov/geo/) under accession number GSE358074 (reviewer token: yfofekykfjuhdov).

## Acknowledgements

We thank all members of the Ward Lab for helpful discussions. We thank Kelly Frazer and the University of California San Diego for providing the iPSC lines through the iPSCORE resource. We thank the Next Generation Sequencing Core Facility at the University of Texas Medical Branch for sequencing the CUT&Tag libraries. The authors acknowledge the Texas Advanced Computing Center (TACC) at The University of Texas at Austin for providing HPC resources that have contributed to the research results reported within this paper (http://www.tacc.utexas.edu). We thank the ENCODE Consortium and the Richard Meyers for making their data freely available.

## Author contributions

M.C.W conceived and designed the study. R.A.O., E.M.P, O.D.J, J.D.H, J.A.G, and A.R.B performed experiments. E.R.M and S.Y analyzed the data. E.R.M and M.C.W wrote the manuscript with input from all authors. M.C.W supervised the work.

