## Supplementary material for "DNA damage induces transient chromatin remodeling at primate endogenous retroviral elements in human cardiomyocytes": S1 Appendix

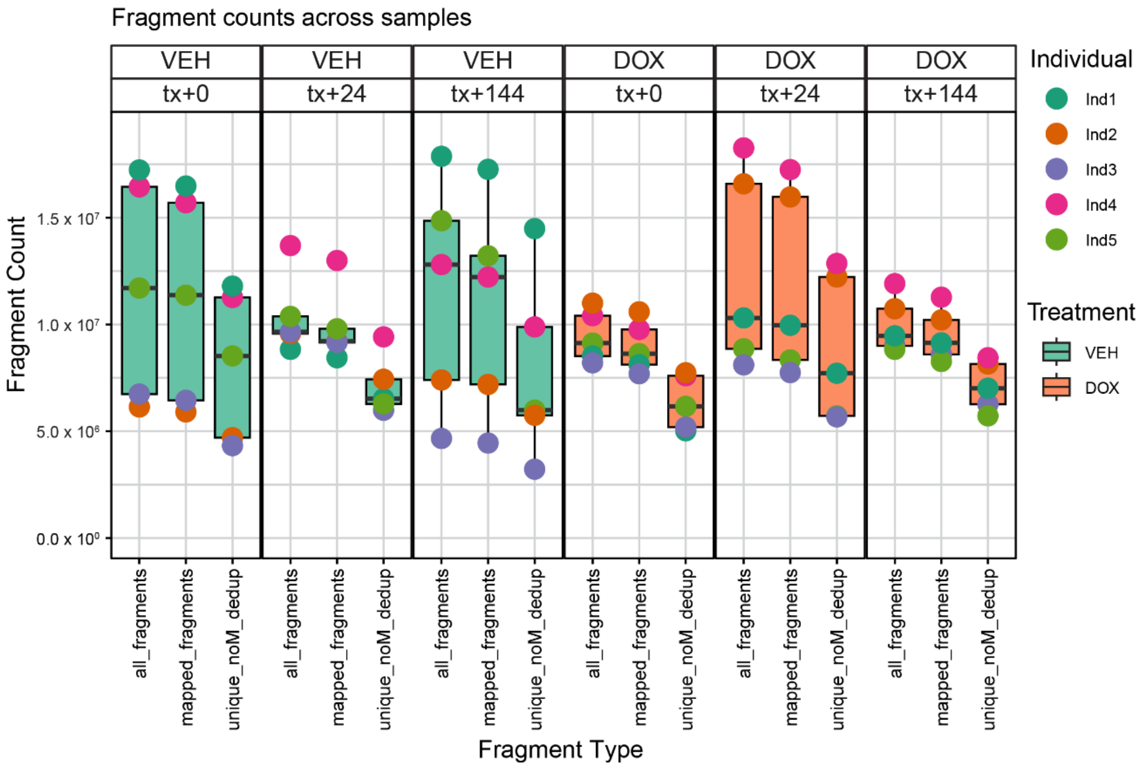


**Supplementary Figure S1: H3K27ac library fragment counts are similar across conditions.** The total number of fragments, the number of fragments that map to hg38, and the number of fragments that remain after removing multimapping fragments and chrM for each sample. Samples for each individual (Ind1: teal; Ind2: orange; Ind3: purple; Ind4: pink; Ind5: green) are grouped by treatment (Vehicle (VEH): green, Doxorubicin (DOX): orange) and recovery time (tx+0; tx+24; tx+144).

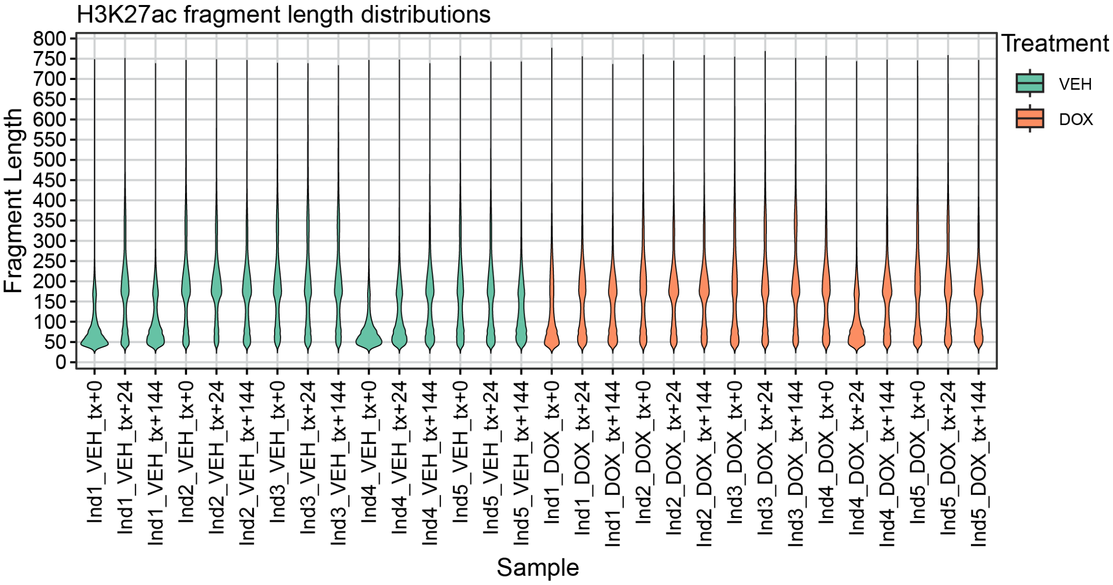


**Supplementary Figure S2: Fragment length distribution corresponds to nucleosomes.** H3K27ac library fragment length distribution for each sample from each treatment (Vehicle (VEH): green; Doxorubicin (DOX): orange) for each Individual (Ind1-5) and each timepoint (tx+0; tx+24; tx+144).

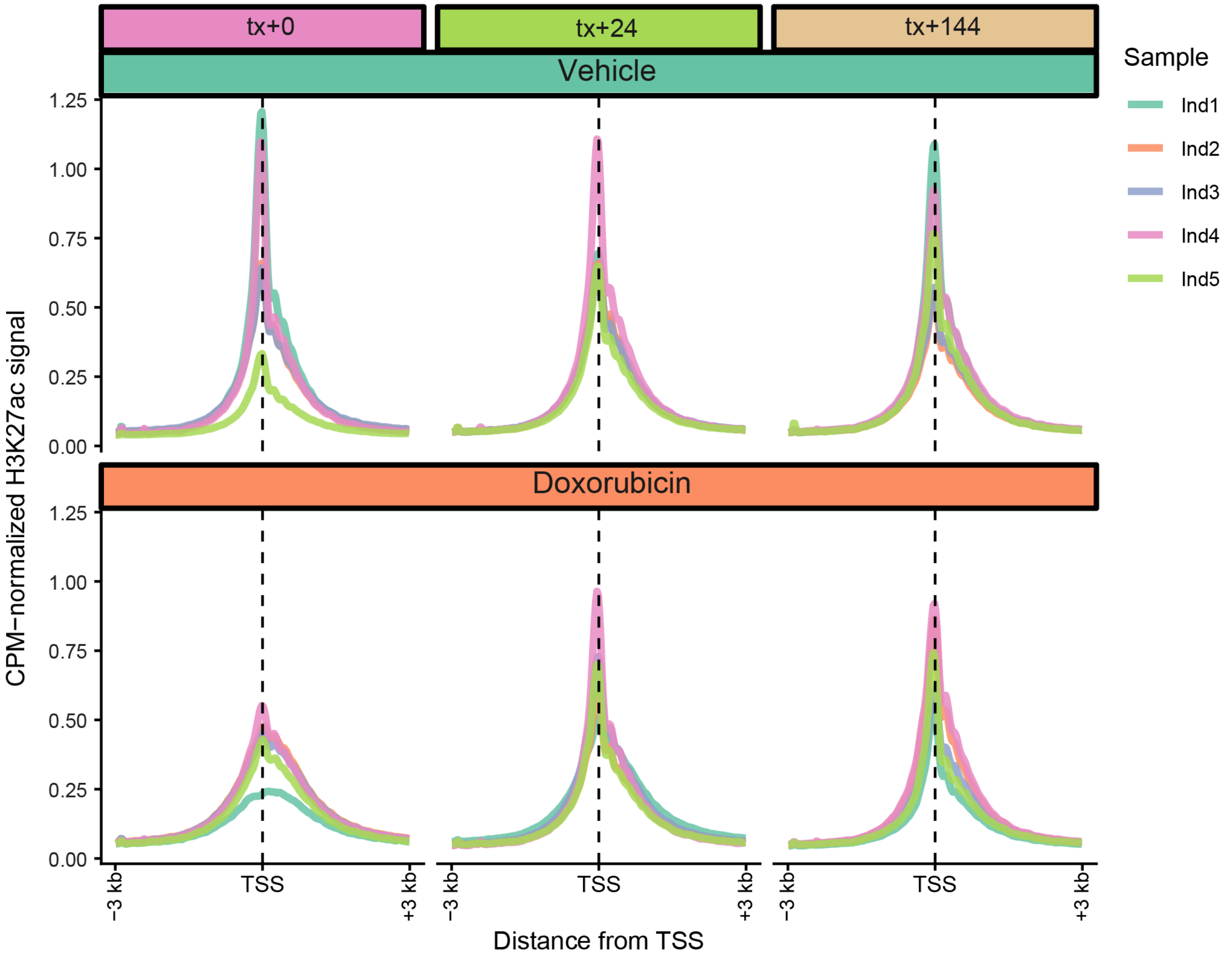


**Supplementary Figure S3: H3K27ac signal is enriched at transcription start sites.** H3K27ac-cpm-normalized signal at the transcription start sites (TSS) of all genes plus 3 kb upstream and downstream of the start site. Lines represent the individual (Ind1: teal; Ind2: orange; Ind3: purple; Ind4: pink; Ind5: green) grouped by treatment (Vehicle (VEH): green; Doxorubicin (DOX): orange) and recovery time (tx+0; tx+24; tx+144).

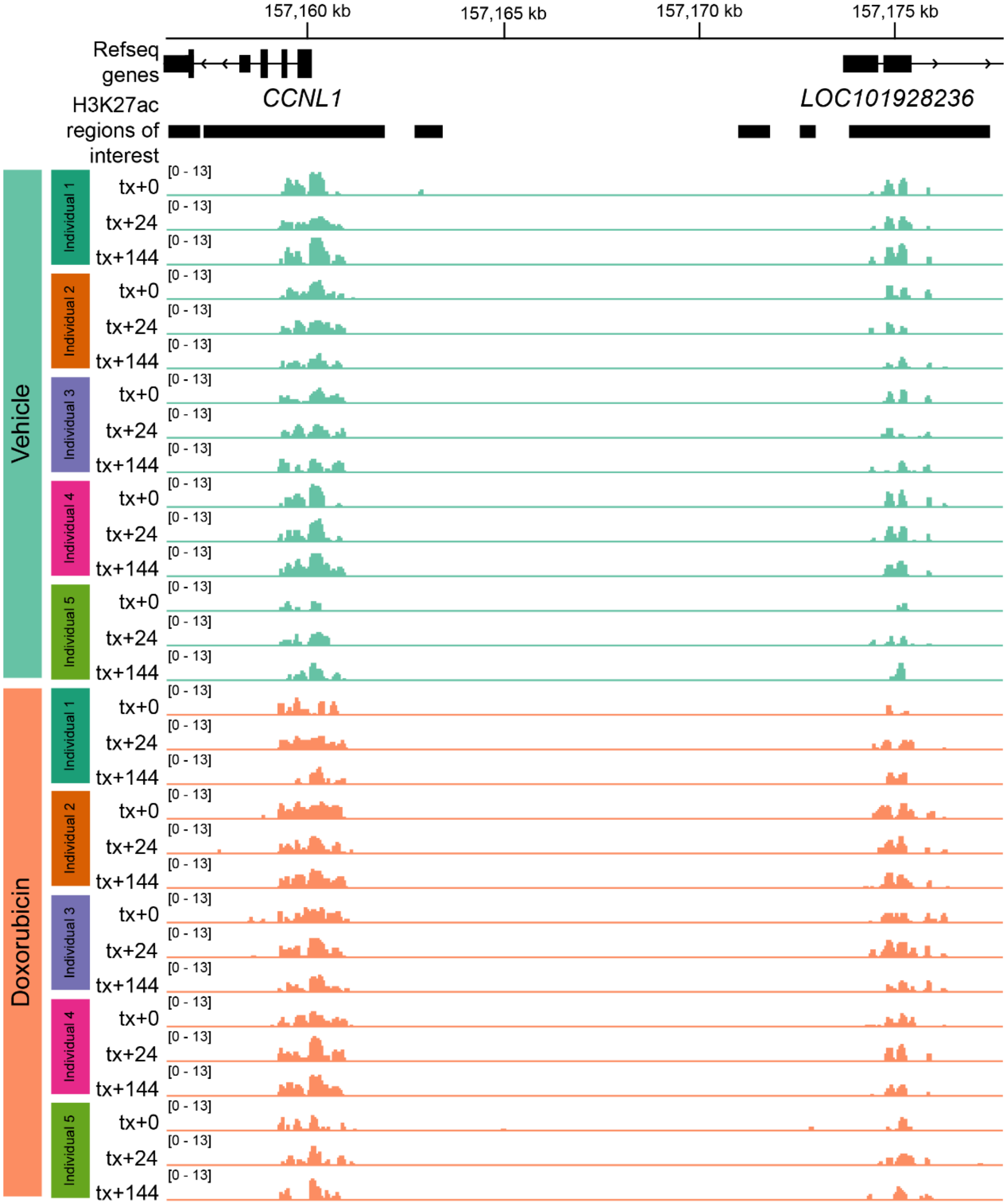


**Supplementary Figure S4: H3K27ac is enriched at individual transcription start sites across samples.** H3K27ac enrichment at the *CCNL1* locus across each individual for each treatment (Vehicle: green; Doxorubicin: orange) and timepoint (tx+0; tx+24; tx+144). Identified H3K27ac-enriched regions are shown as black bars.

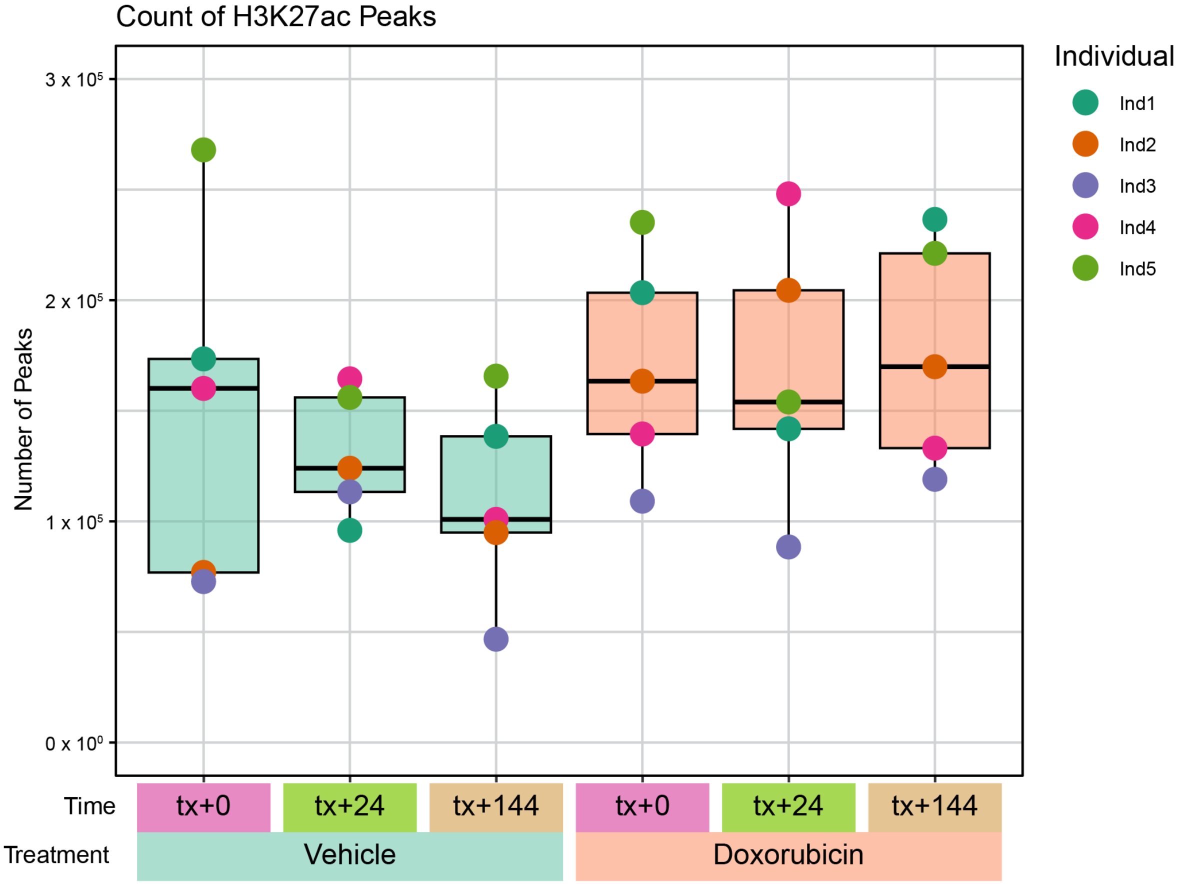


**Supplementary Figure S5: Similar number of H3K27ac peaks are present across conditions.** Total number of peaks for each individual (Ind1: teal; Ind2: orange; Ind3: purple; Ind4: pink; Ind5: green) grouped by treatment (Vehicle: green; Doxorubicin: orange) and timepoint (tx+0; tx+24; tx+144).

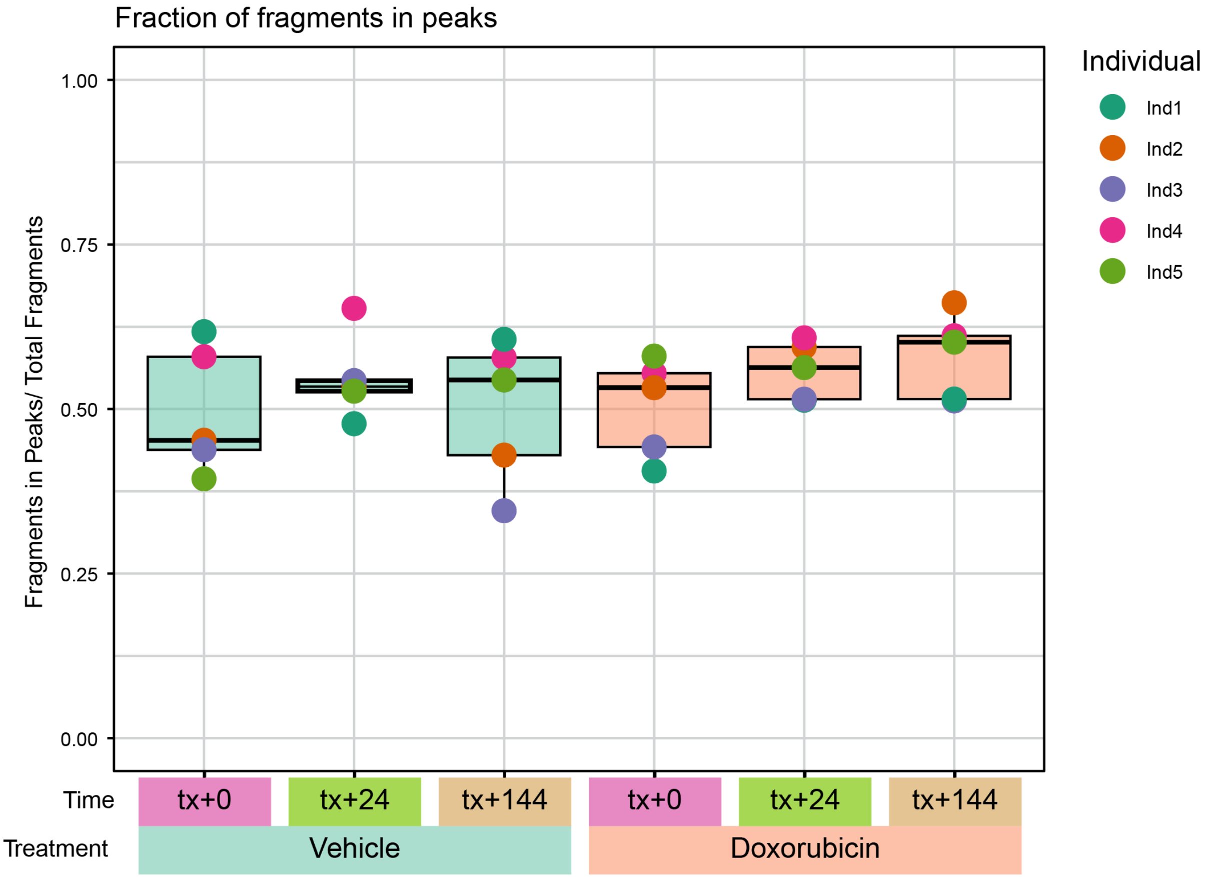


**Supplementary Figure S6: Similar fraction of fragments-in-peaks across conditions.** Total fraction of fragments in peaks (FRIP) for each individual (Ind1: teal; Ind2: orange; Ind3: purple; Ind4: pink; Ind5: green) grouped by treatment (Vehicle: green; Doxorubicin: orange) and timepoint (tx+0; tx+24; tx+144). FRIP is calculated as the number of fragments within the peaks identified for each sample divided by the total number of fragments of that sample.

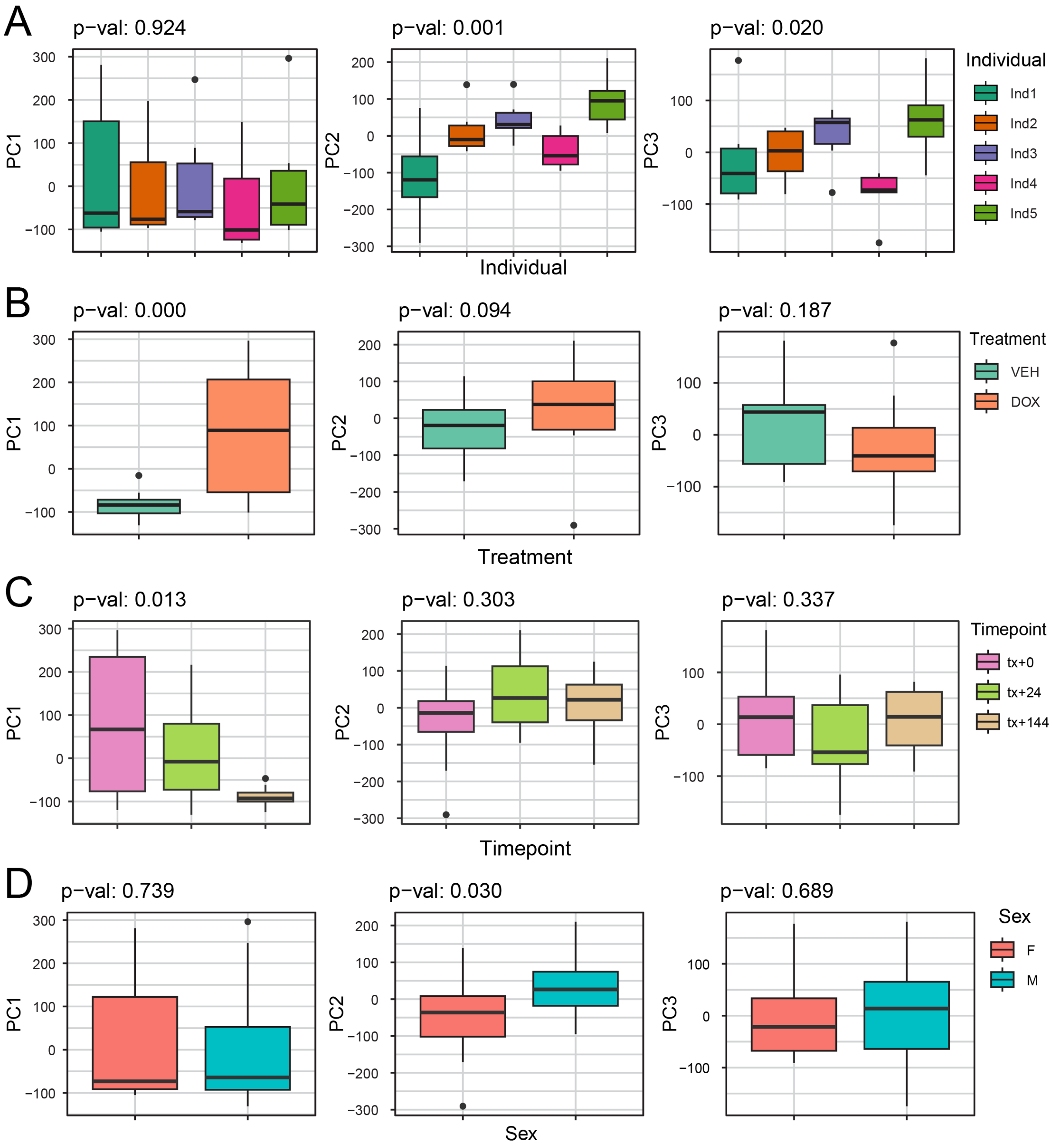


**Supplementary Figure S7: Treatment and time associate with the primary source of variation in the data.** Demonstration of variance contributed to the first three principal components (PC) by individual, treatment, timepoint and sex. **A)** Variance of individual (Ind1: teal; Ind2: orange; Ind3: purple; Ind4: pink; Ind5: green) as a function of PC1, PC2, and PC3. The correlation between individual and each PC is calculated using a linear model. *P* values represent the significance of the F-statistic from the model. **B)** Variance of treatment (Vehicle (VEH): green; Doxorubicin (DOX): orange) as a function of PC1, PC2, and PC3. **C)** Variance of timepoint (tx+0: pink; tx+24: green; tx+144: tan) as a function of PC1, PC2, and PC3. **D)** Variance of sex (Female (F): salmon; Male (M): turquoise) as a function of PC1, PC2, and PC3.

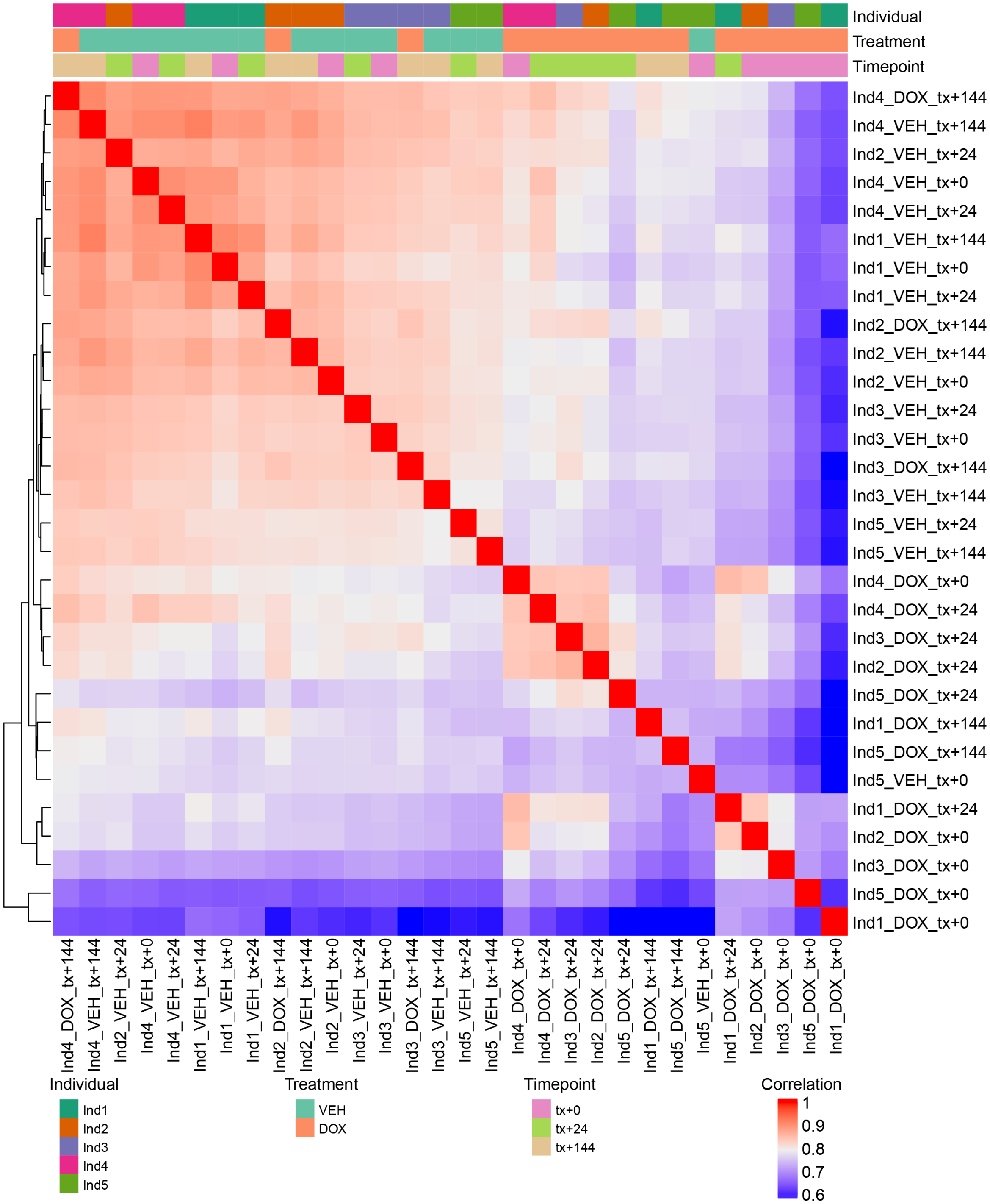


**Supplementary Figure S8: H3K27ac CUT&Tag data clusters by treatment and time.** Pearson correlation of $\log_2$ cpm values across all pairs of samples at the 150,071 H3K27ac regions. Samples are annotated by individual (Ind1: teal; Ind2: orange; Ind3: purple; Ind4: pink; Ind5: green), treatment (Vehicle (VEH): green; Doxorubicin (DOX): orange) and timepoint (tx+0: pink; tx+24: green; tx+144: tan).

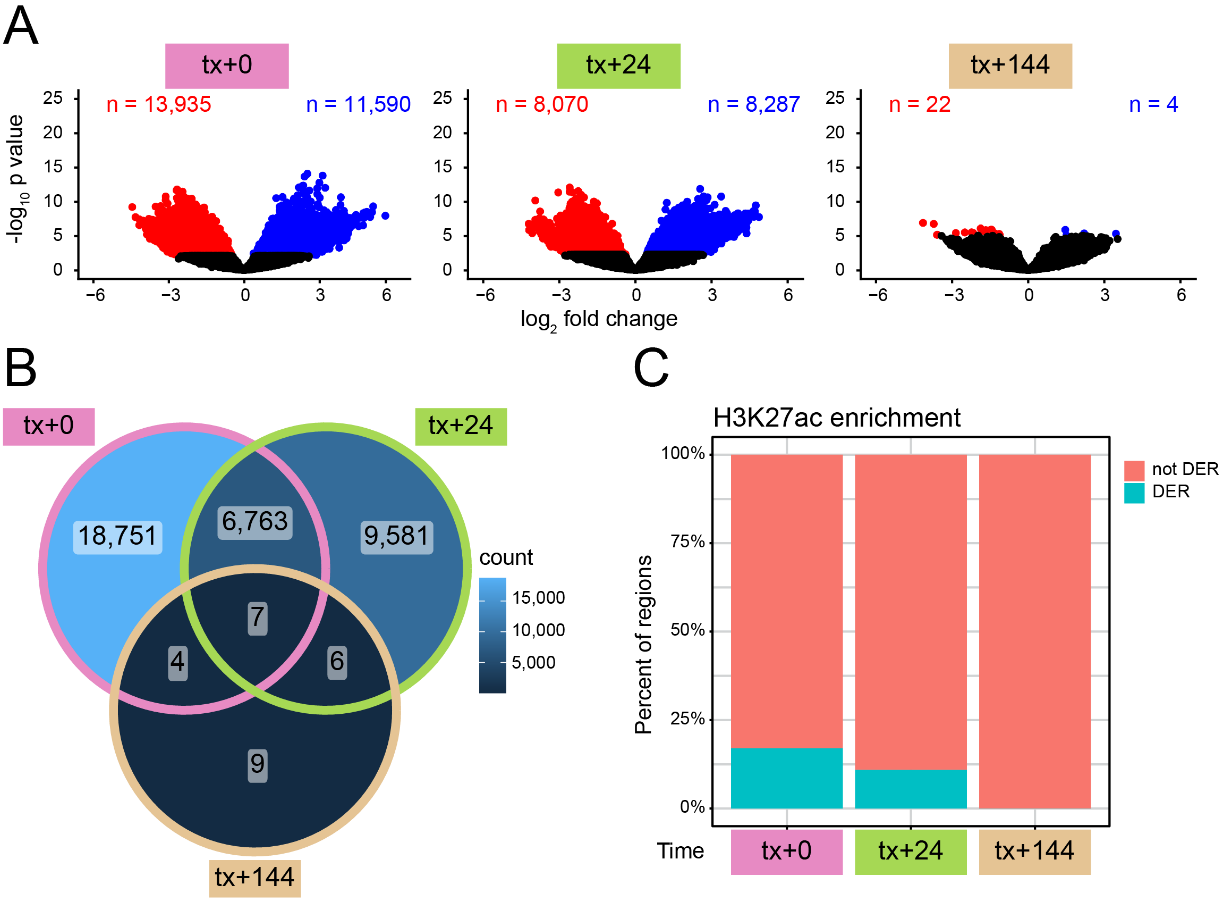


**Supplementary Figure S9: Thousands of H3K27ac regions are differentially enriched between DOX and VEH at tx+0 and tx+24. A)** Volcano plots representing H3K27ac-enriched regions that are classified as differentially enriched regions (DER) between Doxorubicin (DOX) and Vehicle (VEH; increased H3K27ac in response to DOX: blue; decreased H3K27ac in response to DOX: red) at each timepoint (tx+0; tx+24; tx+144). **B)** Overlap of DERs across timepoints (tx+0; tx+24; tx+144). **C)** Percentage of H3K27ac-enriched regions that are classified as DERs (turquoise) at each timepoint (tx+0; tx+24; tx+144).

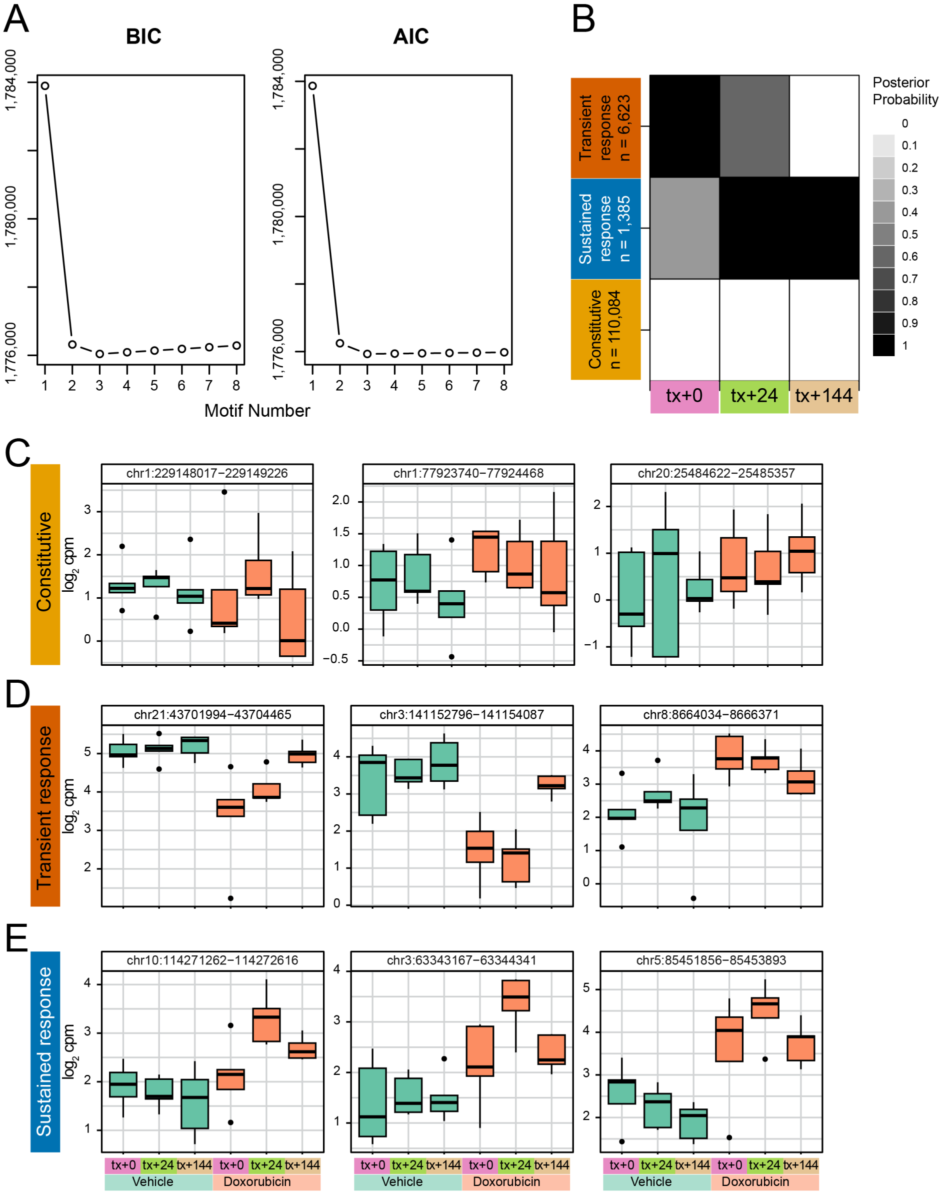


**Supplementary Figure S10: H3K27ac regions can be clustered into three groups following DOX treatment. A)** Bayesian information criterion (BIC) and Akaike information criterion (AIC) at increasing numbers of Cormotif correlation motifs following joint modeling of pairs of tests. **B)** Three drug response motifs were identified following joint modeling of test pairs. Shades of black represent posterior probabilities of regions being differentially enriched between Vehicle and Doxorubicin at each timepoint. Regions are classified as Constitutive (n = 110,084), Transient response (n = 6,623) and Sustained response (n = 1,385). **C)** Three representative regions belonging to the Constitutive motif. H3K27ac enrichment ($\log_2$ cpm) is shown at genomic regions for each treatment (Vehicle: green; Doxorubicin: orange) at each timepoint (tx+0; tx+24; tx+144) for each individual. **D)** Three representative regions belonging to the Transient response motif. **E)** Three representative regions belonging to the Sustained response motif.

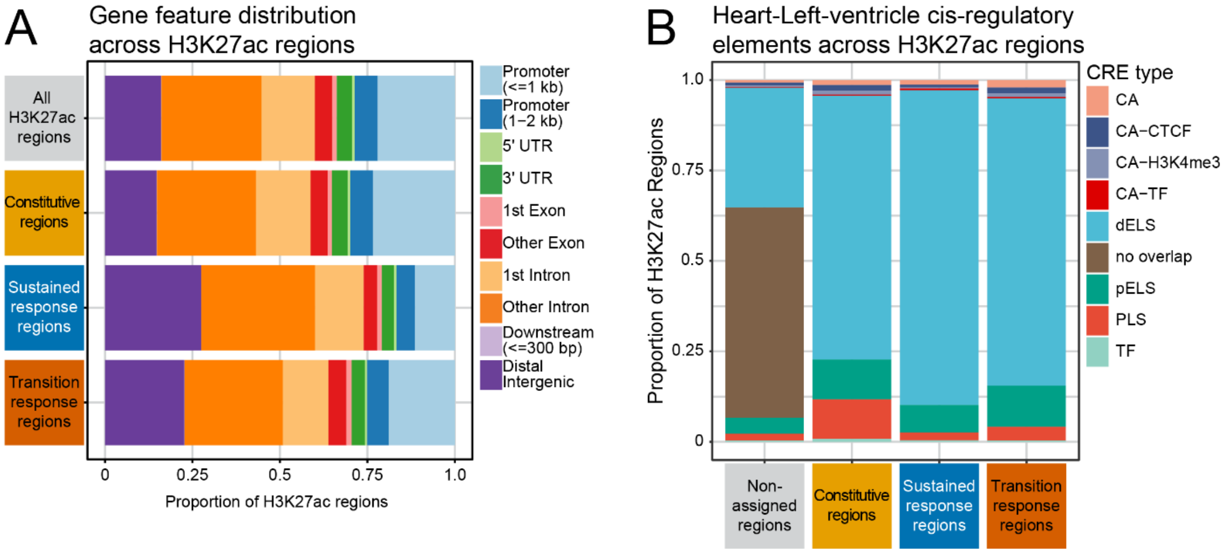



**Supplementary Figure S11: H3K27ac response clusters show distinct genomic feature enrichment. A)** H3K27ac-enriched regions (All, Constitutive, Sustained response, Transient response) were classified according to their genomic locations relative to transcription start sites, exons, introns, and intergenic regions using ChIPseeker (Wang *et al*., 2022). **B)** Candidate *cis*-Regulatory Elements (cREs) from the heart-left ventricle of a female adult (53 years) were downloaded from the SCREEN database (Moore *et al*., 2026). H3K27ac response regions (Non-assigned, Constitutive, Sustained response and Transient response) that intersected a cRE by at least 1 bp were counted as overlapping the cRE. Abbreviations: constitutively accessible (CA), CA-with CTCF signal (CA-CTCF), CA with H3K4me3 signal (CA-H3K4me3), CA overlapping a known transcription factor binding location (CA-TF), distal enhancer-like sequence (dELS), proximal enhancer-like sequence (pELS), promotor-like sequence (PLS), and transcription factor binding sequence (TF).

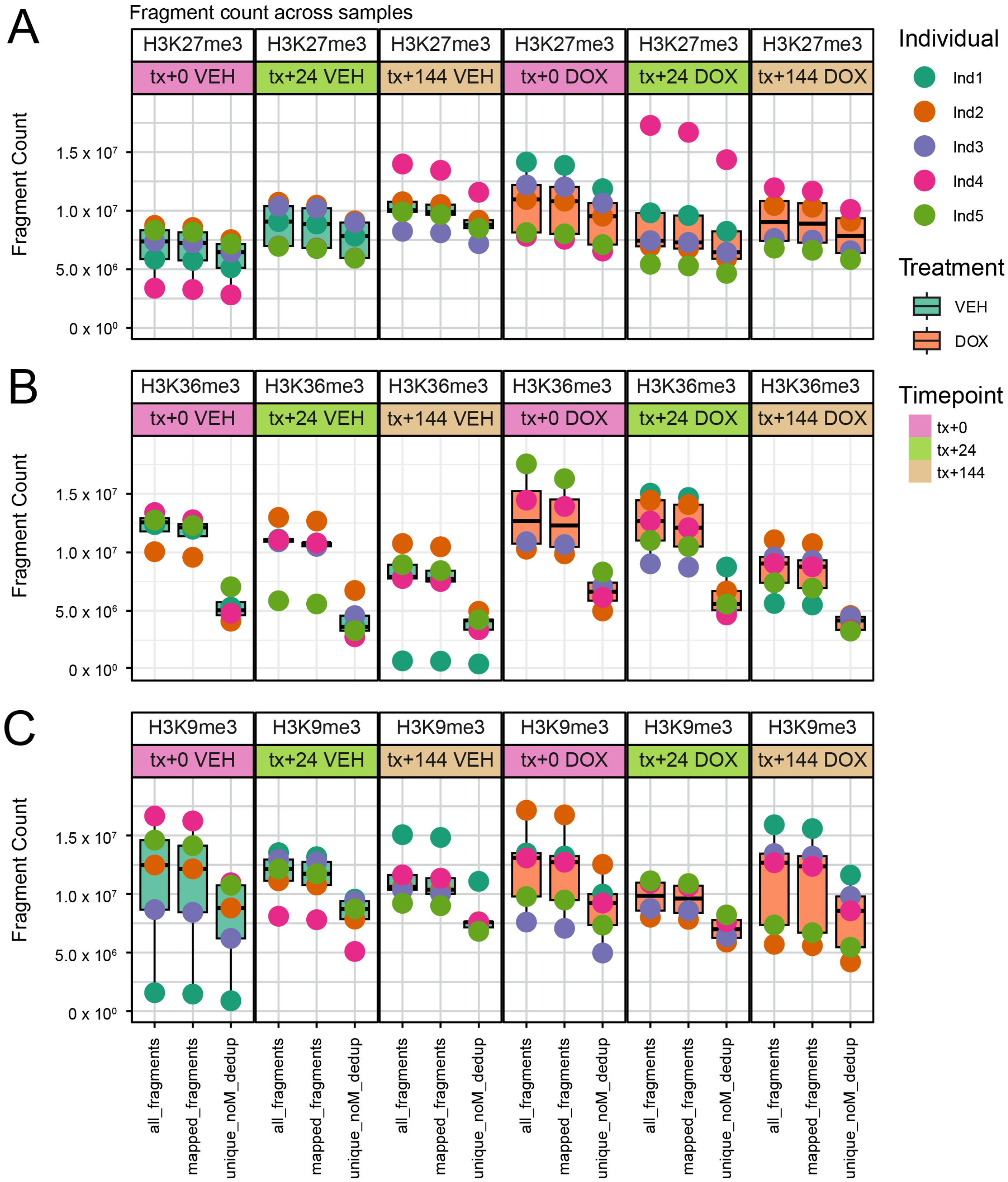


**Supplementary Figure S12: H3K27me3, H3K36me3 and H3K9me3 library fragment counts are similar across conditions. A)** The total number of H3K27me3 fragments, the number of fragments that map to hg38, and the number of fragments that remain after removing multimapping fragments and chrM for each sample. Samples for each individual (Ind1: teal; Ind2: orange; Ind3: purple; Ind4: pink; Ind5: green) are grouped by treatment (Vehicle (VEH): green, Doxorubicin (DOX): orange) and recovery time (tx+0; tx+24; tx+144). **B)** H3K36me3 read fragments as described in A). **C)** H3K9me3 read fragments as described in A).

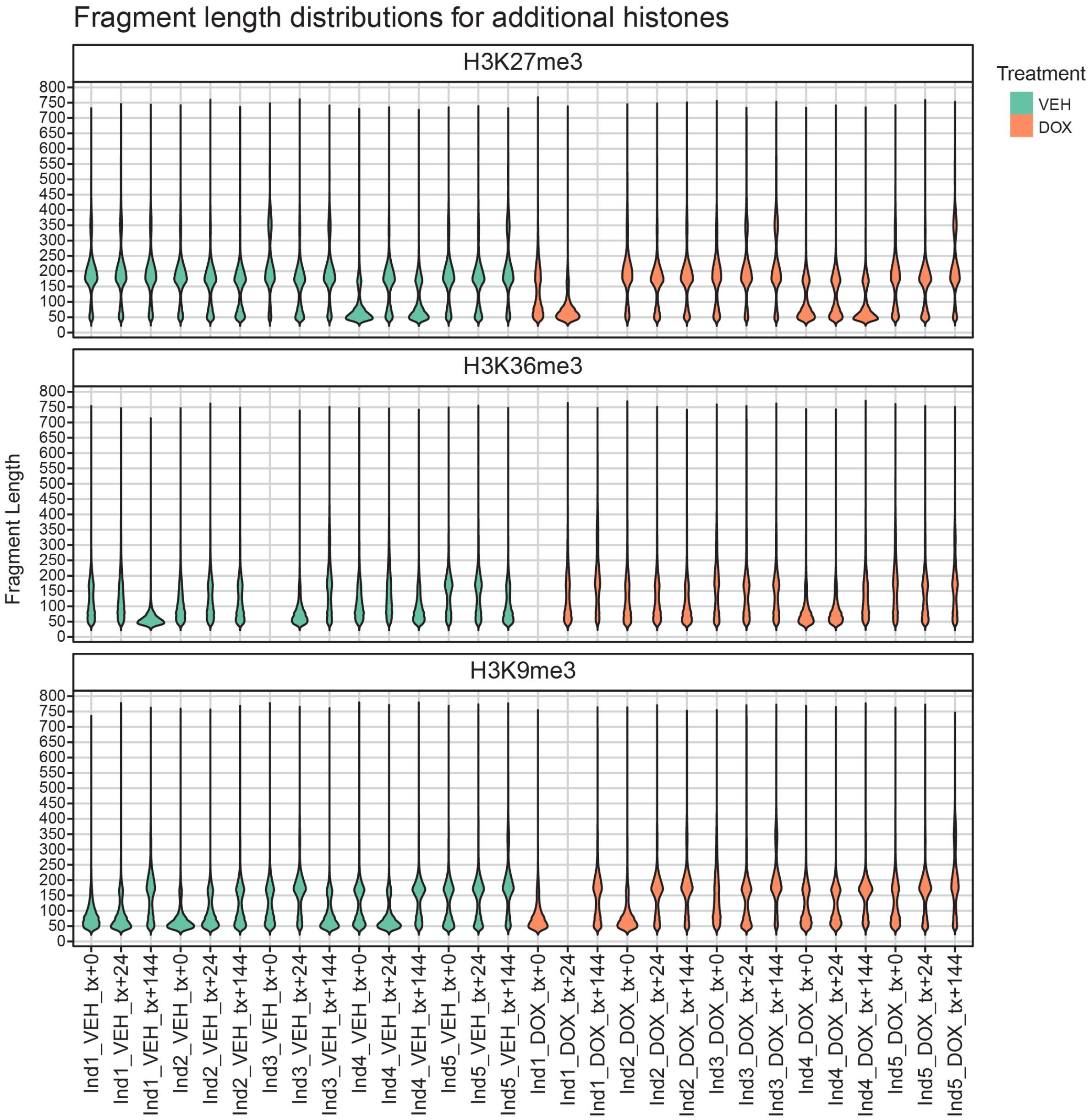



**Supplementary Figure S13: Fragment length distribution of H3K27me3, H3K36me3 and H3K9me3 libraries corresponds to nucleosomes.** H3K27me3, H3K36me3 and H3K9me3 fragment length distribution for each sample from each treatment (Vehicle (VEH): green; Doxorubicin (DOX): orange) for each Individual (Ind1-5) and each timepoint (tx+0; tx+24; tx+144). The empty spaces at H3K27me3 Ind1_DOX_tx+144, H3K36me3 Ind3_VEH_tx+0 and Ind1_DOX_tx+0, and H3K9me3 Ind1_DOX_tx+24 represent samples with unsuccessful library generation.

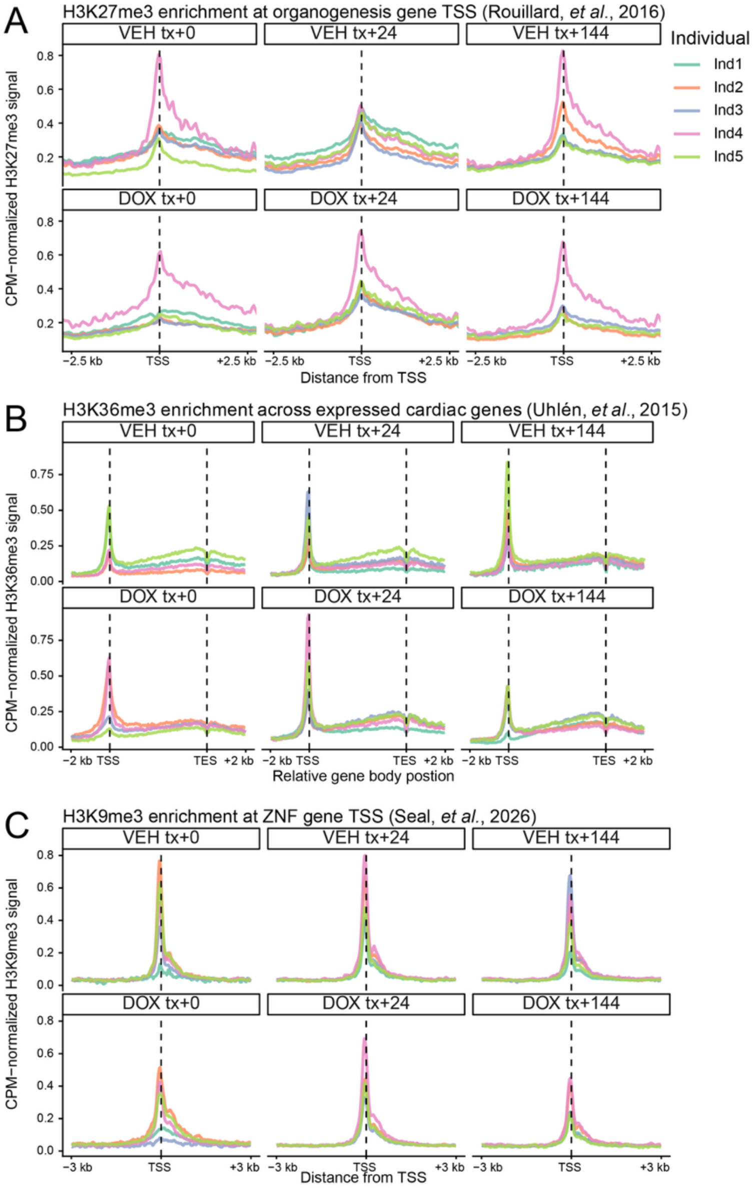


**Supplementary Figure S14: H3K27me3, H3K36me3 and H3K9me3 show characteristic enrichment patterns at transcription start sites of relevant genes. A)** H3K27me3 enrichment at the TSS of organogenesis genes. Genes were selected from the Gene Ontology term GO:0048513 and identified by the Harmonizome database (Rouillard *et al*., 2016; accessed 9-20-26). Each line represents an individual (Ind1: teal; Ind2: orange; Ind3: purple; Ind4: pink; Ind5: green) and are grouped by treatment and recovery timepoint. The dashed line represents the transcription start site (TSS). **B)** H3K36me3 enrichment is shown across selected gene bodies. Genes selected are expressed in human heart tissue (normalized transcripts per million >= 50) from the Human Protein Atlas (Uhlèn *et al*., 2015) and iPSC-derived cardiomyocytes (Pfortmiller *et al.,* 2026). The TSS and transcription end site (TES) are shown. **C)** H3K9me3 enrichment at TSS of zinc finger genes (ZNFs). A list of ZNF genes was obtained from HGNC database (Seal *et al.,* 2026).

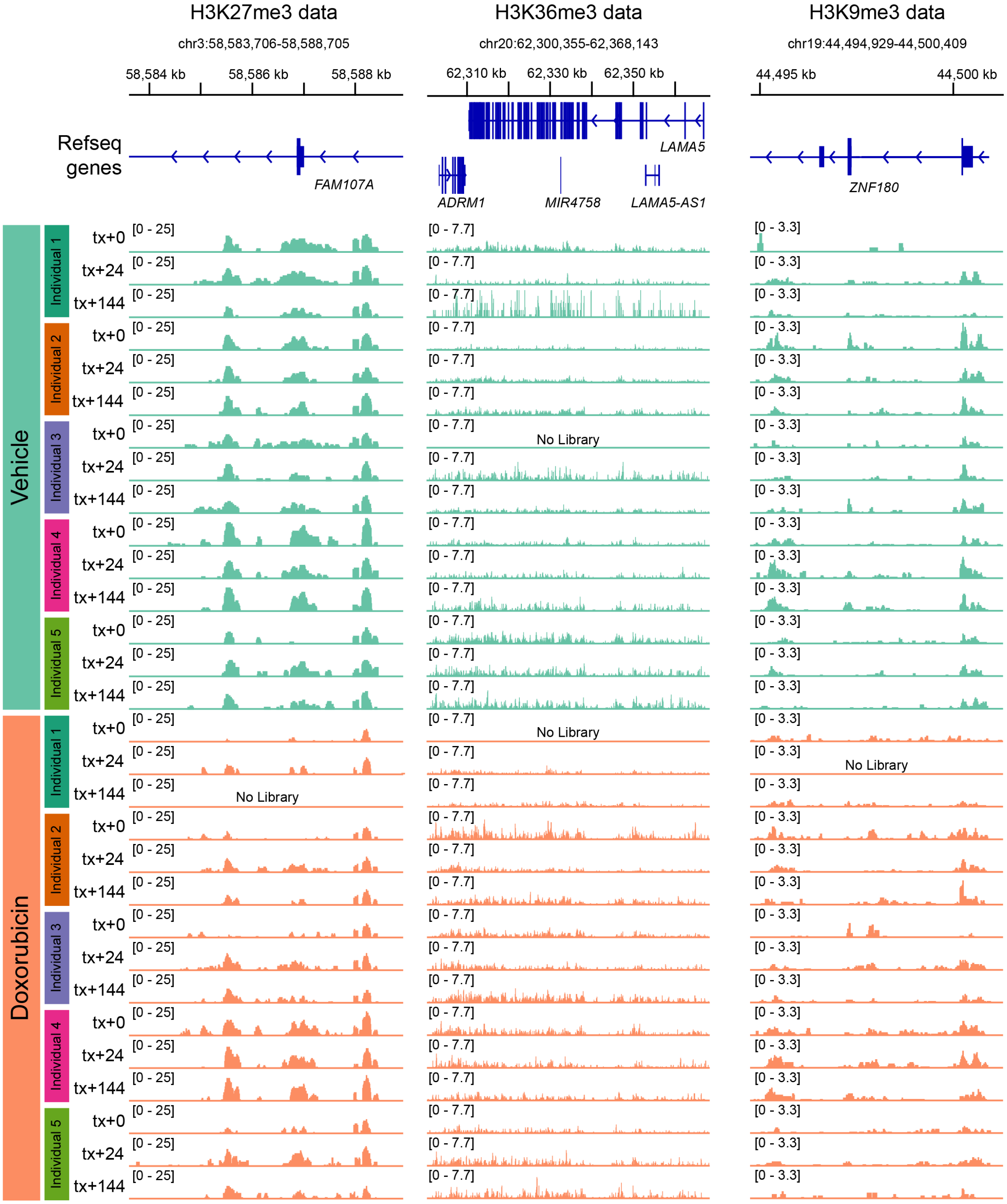


**Supplementary Figure S15: H3K27me3, H3K36me3 and H3K9me3 are enriched at individual transcription start sites across samples.** H3K27me3, H3K36me3 and H3K9me3 enrichment at selected loci across each individual for each treatment (Vehicle: green; Doxorubicin: orange) and timepoint (tx+0; tx+24; tx+144). ‘No Library’ denotes samples that failed to produce a sequencing library for that histone mark.

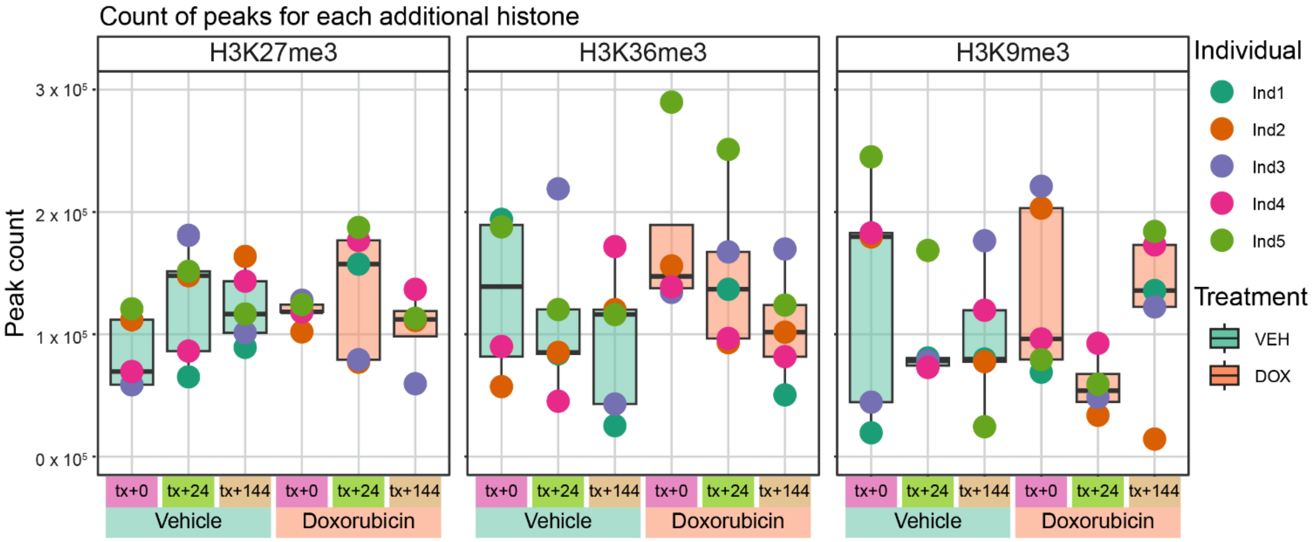


**Supplementary Figure S16: Similar number of H3K27me3, H3K36me3 and H3K9me3 peaks are present across conditions.** Total number of peaks for each individual (Ind1: teal; Ind2: orange; Ind3: purple; Ind4: pink; Ind5: green) grouped by treatment (Vehicle: green; Doxorubicin: orange) and timepoint (tx+0; tx+24; tx+144) for each histone modification (H3K27me3, H3K36me3, H3K9me3).

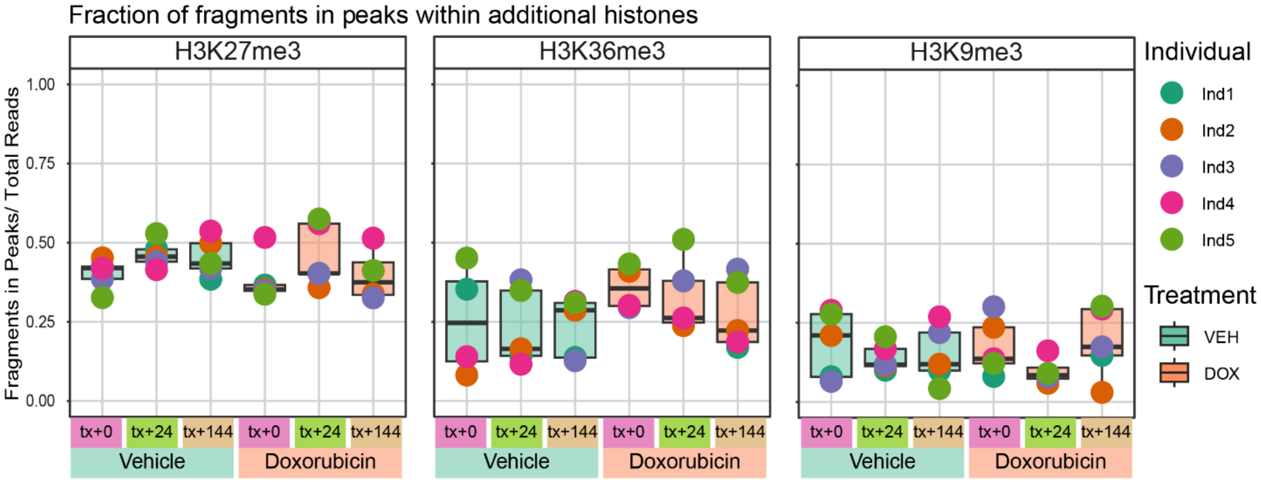


**Supplementary Figure S17: Similar fraction of fragments-in-peaks for H3K27me3, H3K36me3 and H3K9me3 across conditions.** Total fraction of fragments in peaks (FRIP) for each individual (Ind1: teal; Ind2: orange; Ind3: purple; Ind4: pink; Ind5: green) grouped by treatment (Vehicle: green; Doxorubicin: orange) and timepoint (tx+0; tx+24; tx+144). FRIP is calculated as the number of fragments within the peaks identified for each sample divided by the total number of fragments of that sample.

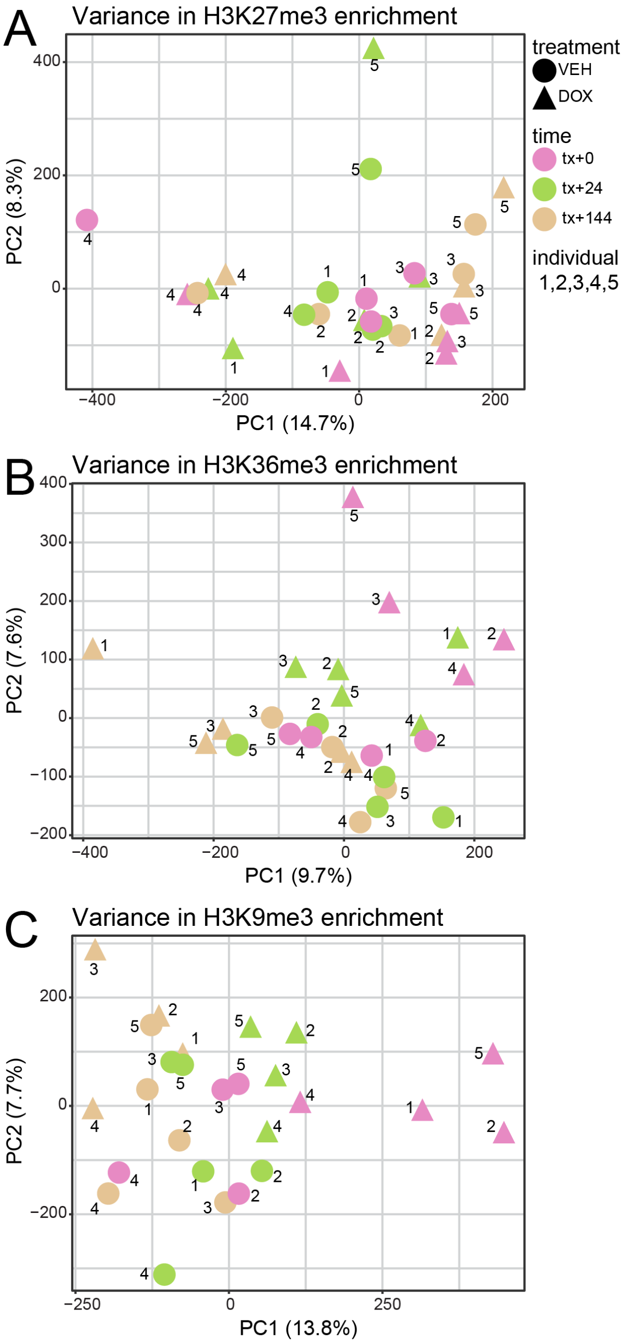



**Supplementary Figure S18: Variance in enrichment differs across histone modifications.** **A)** Principal component analysis (PCA) of H3K27me3 enrichment across 29 samples from five individuals (Ind: 1, 2, 3, 4, 5) from two treatments (DOX: triangles, VEH: circles) at three timepoints (tx+0: pink; tx+24: green; tx+144: tan). Data is representative of $\log_2$ cpm values at 150,464 regions. **B)** PCA of H3K36me3 enrichment across 27 samples from five individuals, with two treatments at three timepoints. Data is representative of $\log_2$ cpm values at 218,647 regions. **C)** PCA of H3K9me3 enrichment across 26 samples from five individuals, with two treatments at three timepoints. Data is representative of $\log_2$ cpm values at 186,724 regions.

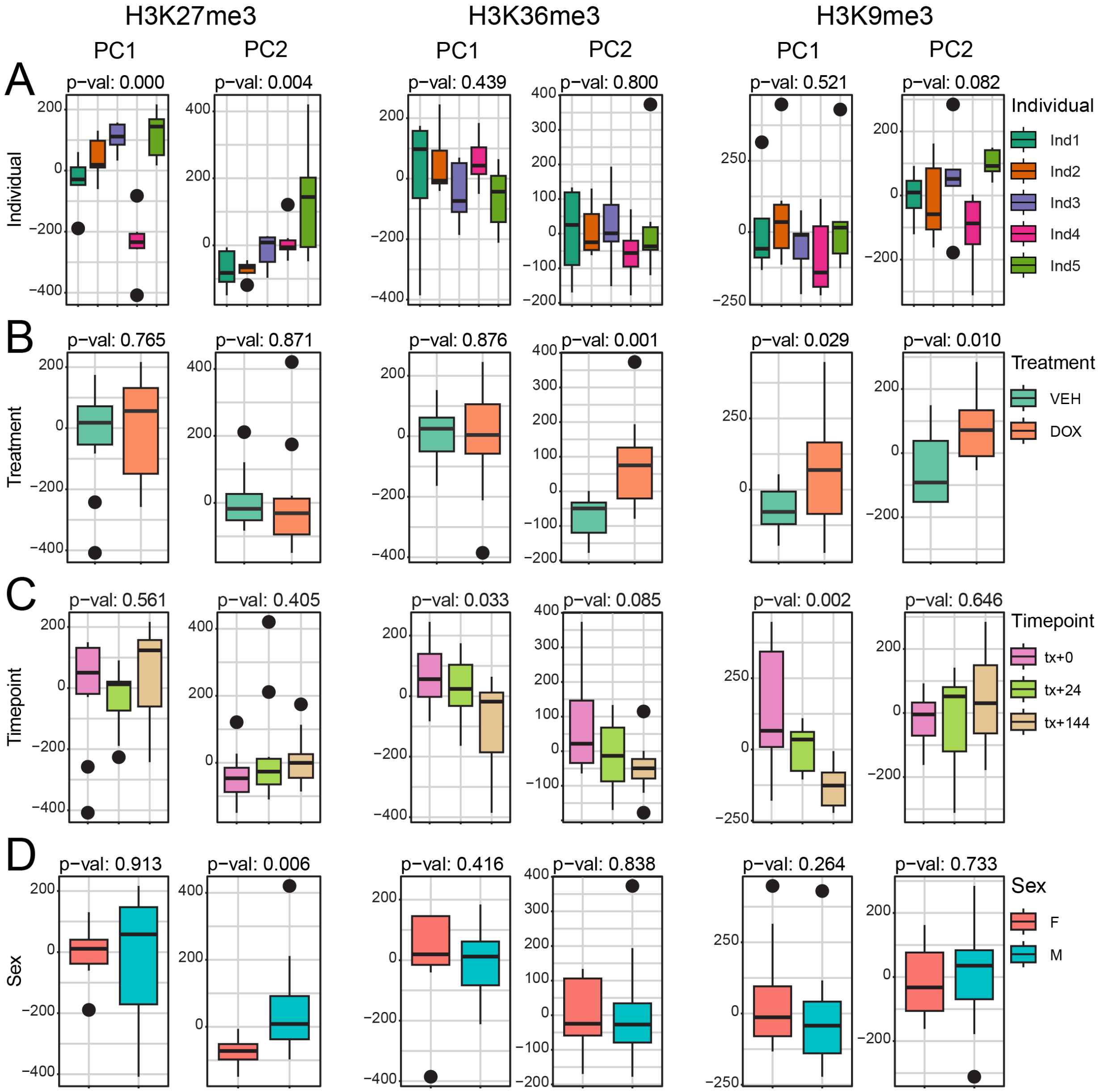


**Supplementary Figure S19: Treatment and time associate with the primary source of variation in the H3K36me3 and H3K9me3 data, while individual associates with the primary source of variation in the H3K27me3 data.** Demonstration of variance contributed to the first three principal components (PC) by individual, treatment, timepoint and sex for H3K27me3, H3K36me3 and H3K9me3. **A)** Variance of individual (Ind1: teal; Ind2: orange; Ind3: purple; Ind4: pink; Ind5: green) as a function of PC1, PC2, and PC3. The correlation between individual and each PC is calculated using a linear model. *P* values represent the significance of the F-statistic from the model. **B)** Variance of treatment (Vehicle (VEH): green; Doxorubicin (DOX): orange) as a function of PC1, PC2, and PC3. **C)** Variance of timepoint (tx+0: pink; tx+24: green; tx+144: tan) as a function of PC1, PC2, and PC3. **D)** Variance of sex (Female (F): salmon; Male (M): turquoise) as a function of PC1, PC2, and PC3.

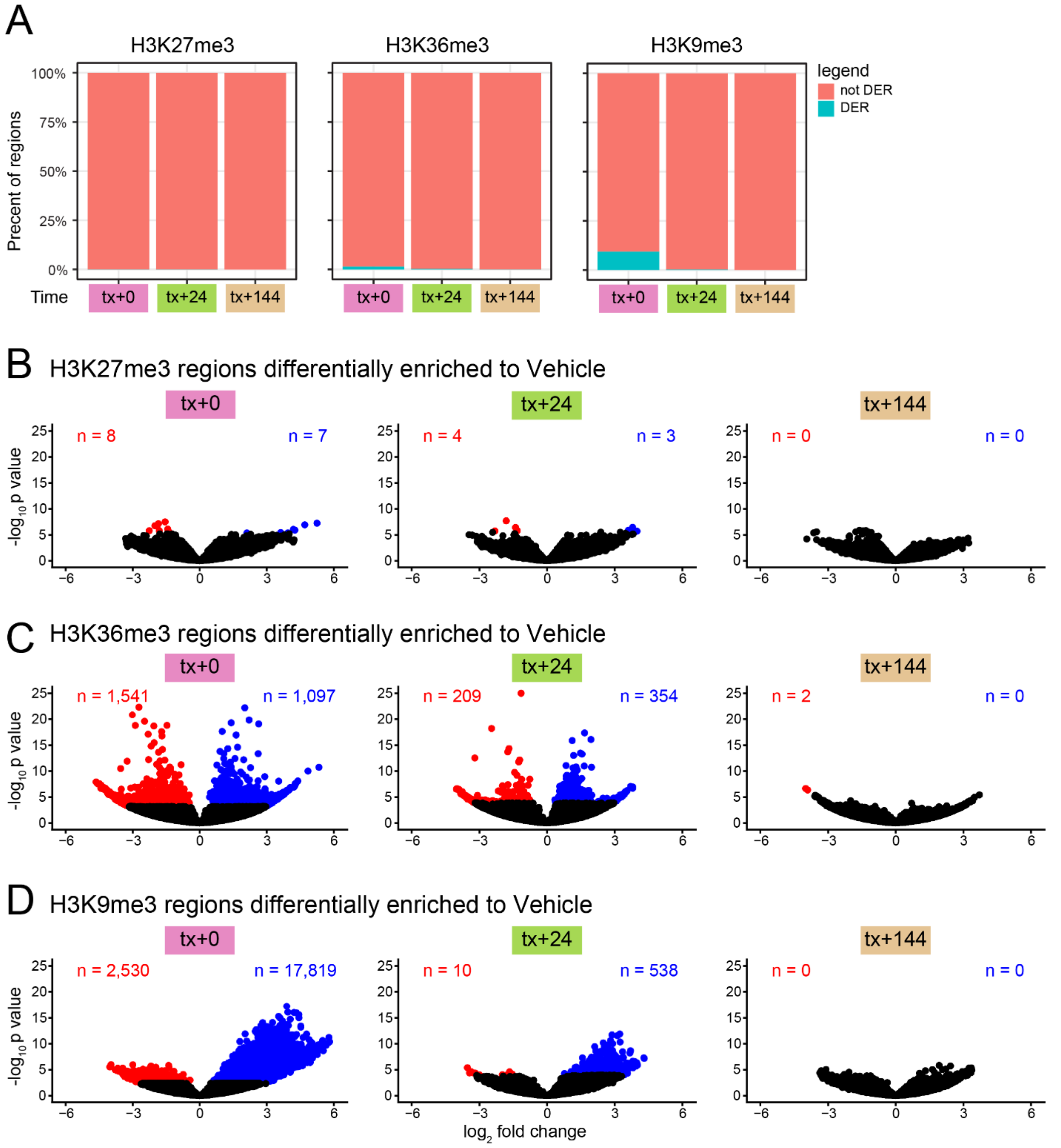


**Supplementary Figure S20: Variable response to DOX treatment across H3K27me3, H3K36me3 and H3K9me3. A)** Percentage of H3K27me3, H3K36me3 and H3K9me3 enriched regions that are classified as differentially enriched regions (DER; teal) at each timepoint (tx+0; tx+24; tx+144). **B)** Volcano plots representing H3K27me3 enriched regions that are classified as DERs between Doxorubicin (DOX) and Vehicle (VEH; increased H3K27me3 in response to DOX: blue; decreased H3K27me3 in response to DOX: red) at each timepoint (tx+0; tx+24; tx+144). **C)** As in B) for H3K36me3. **D)** As in B) for H3K9me3.

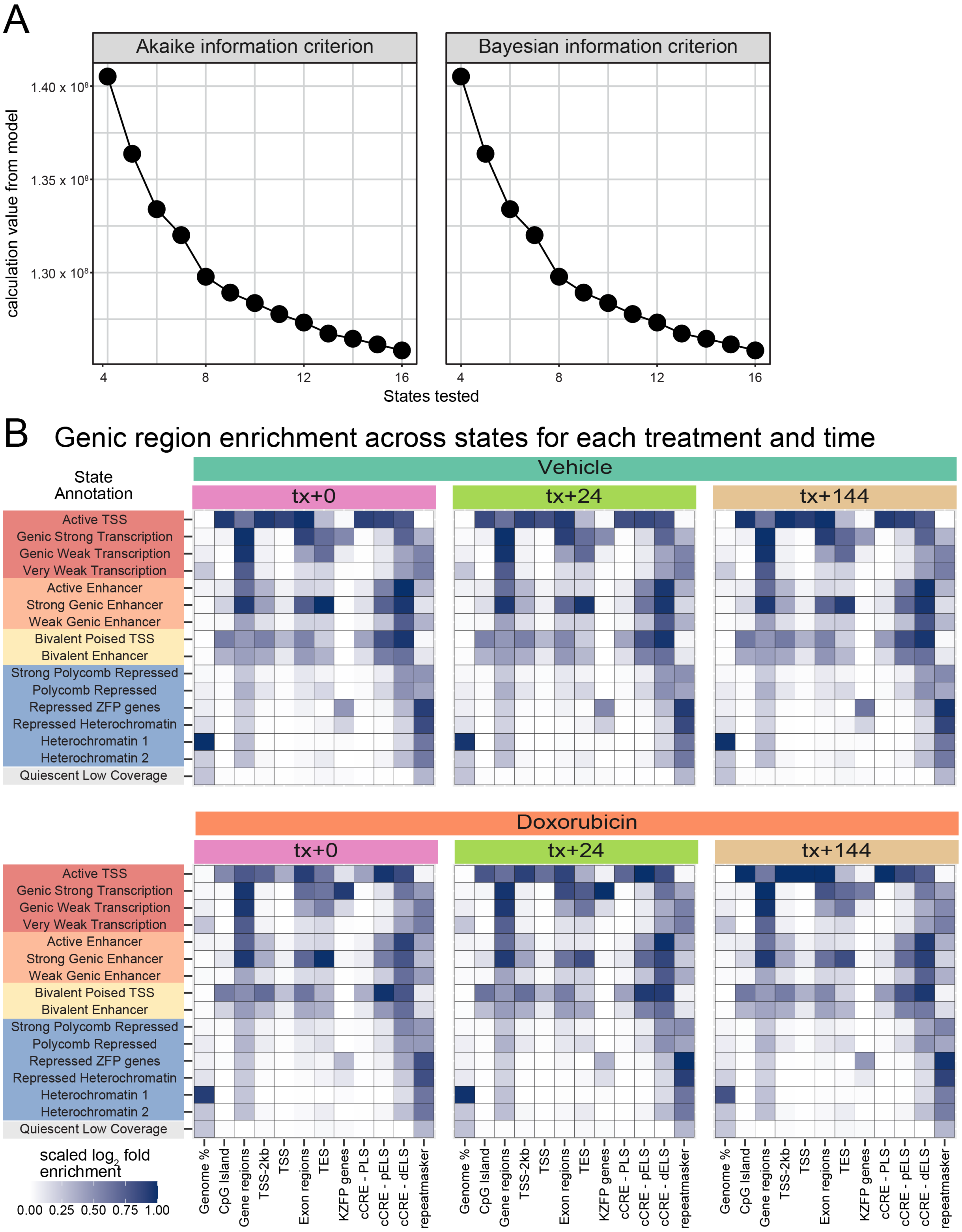



**Supplementary Figure S21: 16-state chromatin model is the best fit for the four types of histone modifications across treatments and time. A)** The Bayesian information criterion (BIC) and Akaike information criterion (AIC) of four to 16 possible model states tested using ChromHMM (Ernst & Kellis, 2010). The 16-state model was selected based on the lowest AIC and BIC values tested. **B)** Scaled $\log_2$ fold enrichment of genomic features across the 16 chromatin states for each treatment and timepoint. Chromatin states were annotated based on their histone modification patterns with the corresponding state assignments indicated for each treatment and timepoint.
